# Human pluripotent stem cells are selectively vulnerable to mesendoderm gene activation

**DOI:** 10.64898/2026.12.09.769791

**Authors:** Nan Zhang, Denis Torre, Daniel M. Cizin, Tingfeng Guo, Mikyoung Shim, Jiahui Zhao, Renhe Luo, Nan Hu, Kihyun Lee, Thomas M. Norman, Danwei Huangfu

## Abstract

Human pluripotent stem cells (hPSCs) keep developmental genes restrained yet poised for activation. Whether this restraint is equally robust across lineages remains unclear. We performed CRISPRi Perturb-seq to investigate 1,983 transcription factors and chromatin regulators across pluripotency and definitive endoderm differentiation. Diverse perturbations converged on an endoderm gene module during differentiation, with SOX4 and SOX11 among its strongest restrictors. In hPSCs, combined SOX4/11 loss activated mesendoderm genes while reducing neuroectoderm expression, with approximately one quarter of double-knockout cells coexpressing NANOG and SOX17 proteins versus <1% of controls. We propose that SOX4/11 support neural-associated transcription while suppressing mesendoderm genes, in part by sustaining Polycomb and CoREST expression. More broadly, across 230 published hPSC perturbations, mesendoderm genes were upregulated significantly more frequently than neuroectoderm genes, often without coordinated downregulation of pluripotency genes. Thus, developmental gene programs in hPSCs respond asymmetrically to regulatory perturbations, with the pluripotent state selectively vulnerable to mesendoderm derepression.

## INTRODUCTION

Human pluripotent stem cells (hPSCs) simultaneously sustain pluripotency gene expression and restrain lineage-specific developmental programs. To maintain their developmental potential, this restraint must be reversible, enabling activation of lineage programs in response to differentiation cues. This dual requirement is associated with a bivalent chromatin configuration, in which many developmental genes carry both activating H3K4me3 and repressive H3K27me3 histone modifications at their promoters, and are further occupied by Polycomb repressive complexes^1–3^. Together, these features are thought to keep developmental genes of multiple lineages repressed yet poised for activation^4^. However, whether developmental programs are restrained equally, or whether some are more readily released than others, remains incompletely understood.

Although developmental genes share these chromatin features, distinct lineages are induced under different conditions. In primed hPSCs, TGFβ/Activin/Nodal-SMAD2/3 signaling sustains pluripotency, but can also promote mesendoderm differentiation^5,6^. This dual role creates a continuing need to restrain mesendoderm gene activation while preserving the pathway’s support of pluripotency. SMAD2/3-associated repressors, including SIP1 and SNON, have been shown to contribute to this restraint^7,8^. By contrast, inhibition of Activin/Nodal and BMP signaling promotes neuroectoderm specification, consistent with neural default models^9–11^. Thus, mesendoderm and neuroectoderm may face different mechanisms of restraint within the same pluripotent state.

Studies of individual transcription factors (TFs) and chromatin regulators have provided important insights into developmental gene restraint^7,8,12,13^, but have not established how broadly these regulatory functions are distributed across factors and developmental programs. Large-scale CRISPR screens have expanded the repertoire of known regulators, but have often relied on phenotypic readouts^14–18^, whereas more recent Perturb-seq studies have generally examined either a limited number of regulators or a single cell state^19–22^.

Here, we show that developmental gene restraint in hPSCs is distributed across functionally diverse regulators, with distinct developmental programs differing in their susceptibility to regulatory disruption. Combining CRISPRi Perturb-seq targeting 1,983 TFs and chromatin regulators across pluripotency and endoderm differentiation with analysis of 230 published gene perturbations in hPSCs, we found that mesendoderm genes were activated significantly more frequently than neuroectoderm genes, which instead showed a bias toward downregulation. Mesendoderm activation commonly occurred without broad loss of pluripotency-associated gene expression, suggesting that mesendoderm restraint and pluripotency-associated transcription are partially separable. We further identified SOX4 and SOX11 as regulators with opposing effects on these developmental programs, sustaining neural-associated transcription while restraining mesendoderm activation. Together, these findings reveal a selective vulnerability of hPSCs to mesendoderm gene activation following disruption of diverse transcriptional and chromatin regulators.

## RESULTS

### CRISPRi Perturb-seq of 1,983 TFs and epigenetic regulators across pluripotency and endoderm differentiation

To systematically interrogate transcriptional regulation during early human development, we performed CRISPRi Perturb-seq targeting 1,983 annotated human TFs and epigenetic regulators in idCas9-KRAB human embryonic stem cells (hESCs), profiling two stages derived from a common starting population: undifferentiated pluripotent cells (ES) and cells undergoing definitive endoderm (DE) differentiation (**Figure 1a**). Using a multiplexed library of 13,266 targeting and 1,200 control gRNAs (**Table S1-2**), we obtained 95,717 ES and 157,190 DE cells following quality control (**Figure S1a-d**). To resolve perturbation effects from multiplexed cells, we applied a regression-based framework that models each cell’s transcriptome as a combination of its perturbations, and confirmed robust on-target knockdown (**Figure S1e**). We next identified strong perturbations (active guides) by clustering gRNAs on their regression coefficients and selecting those that display concordant signatures with at least one other gRNA targeting the same gene. This yielded a total of 402 active gRNAs, comprising 145 unique to ES (50 TFs), 203 unique to DE (70 TFs), and 54 active at both stages (24 TFs, **Figure 1b**, **Figure S1f**). Active guides exhibited comparable on-target knockdown and number of differentially expressed genes across the two stages (**Figure 1c,d**).

**Figure 1.**
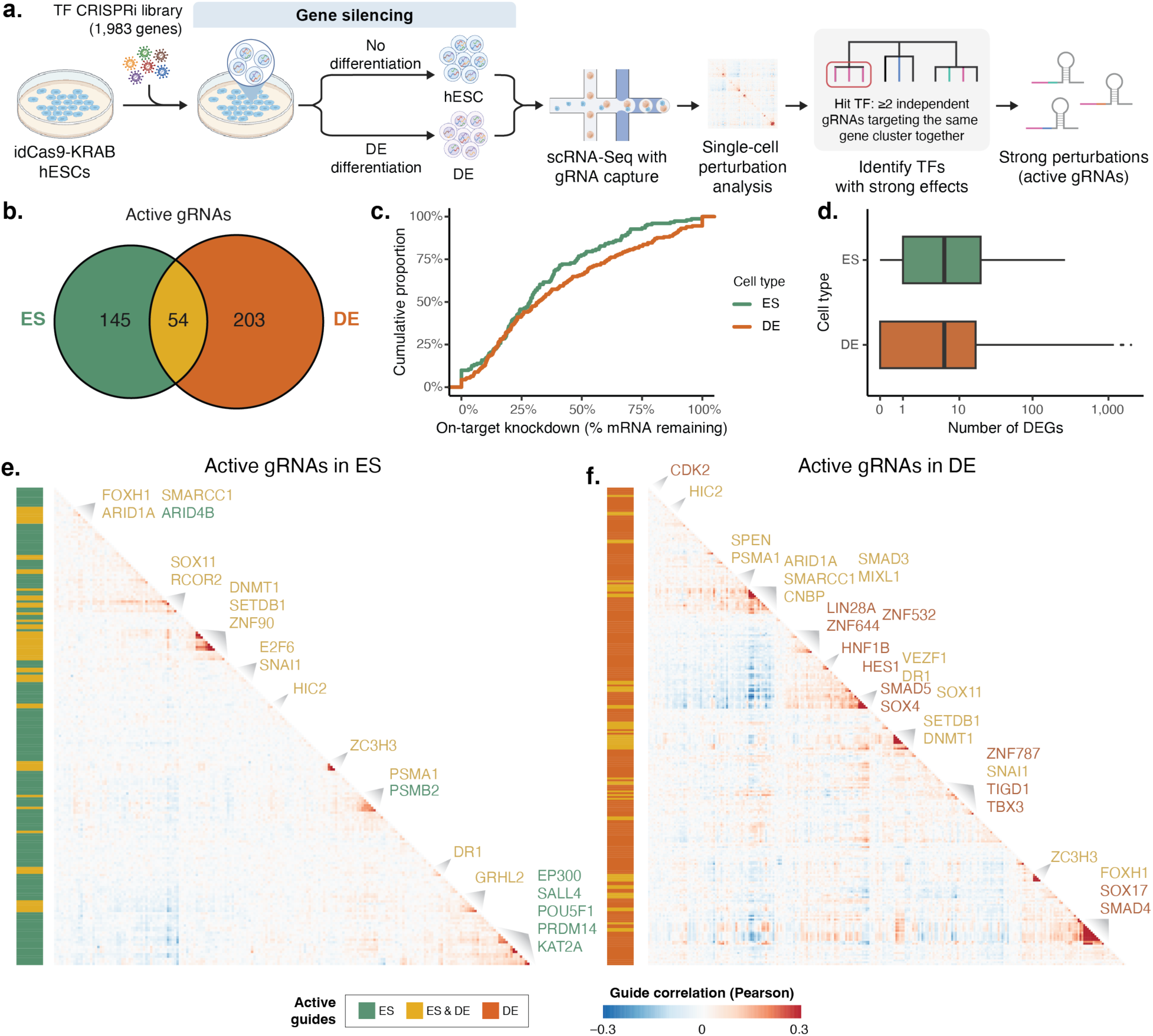
Comprehensive CRISPRi Perturb-seq of 1,983 TFs and epigenetic regulators in human pluripotent stem cells and during human endoderm differentiation. a) Workflow of the screen and identification of strong perturbations (active guides). b) Venn diagram of active guides in ES (green), DE (orange), and both (yellow). c) On-target knock-down statistics for active guides in ES and DE. d) Number of differentially expressed genes (DEGs) per active guide in ES and DE. e) and f) Pairwise Pearson correlations of perturbation profiles among active guides in ES and DE respectively. Column annotations indicate which cell type each gRNA is active in. See also Figures S1-2 and Tables S1-2.

Correlations between perturbation profiles recovered known functional relationships, including pluripotency regulators POU5F1 (OCT4), SALL4 and PRDM14 in ES cells, and Nodal/SMAD signaling components SMAD3, SMAD4 and FOXH1 during DE differentiation (**Figures 1e,f**). We also observed correlated perturbation profiles among BAF complex subunits ARID1A and SMARCC1^23^, and heterochromatin regulators SETDB1 and DNMT1^24,25^. Furthermore, we identified unexpected similarities between pairs of perturbations, including SOX11 and RCOR2, which have been independently implicated in neuronal differentiation^26,27^, but not yet characterized in hESCs. Together, these results establish a perturbation resource that captures both known and previously unrecognized regulatory relationships across pluripotency and endoderm differentiation, which we make available through an interactive web portal (www.huangfulab.com/endoderm-perturbseq, **Figure S2a-c**).

### TF perturbations reveal convergent regulation of developmental gene modules

We next asked how individual regulators affect transcriptional programs, and whether distinct perturbations produce convergent effects. Using Hotspot^28^, we identified modules of co-expressed genes in the DE Perturb-seq dataset at two resolutions: “supermodules”, capturing broad transcriptional programs, and smaller “submodules” of more tightly co-expressed genes (**Figure 2a**). These modules capture diverse biological processes, such as signaling and differentiation (DE-3, DE-4, DE-7, DE-9), cell cycle progression (DE-6, DE-11), and translation (DE-1, **Table S3-4**). To identify modules associated with the acquisition of endoderm identity, we tested their enrichment among genes upregulated during unperturbed DE differentiation^29^. DE-4.1, a submodule within DE-4, showed the strongest enrichment (**Figure S3a-b**), containing key genes associated with mesendoderm specification and endoderm differentiation, including EOMES, NODAL, GSC, MIXL1 and CXCR4, alongside cytoskeletal genes associated with primitive streak formation (**Figure 2b**).

**Figure 2.**
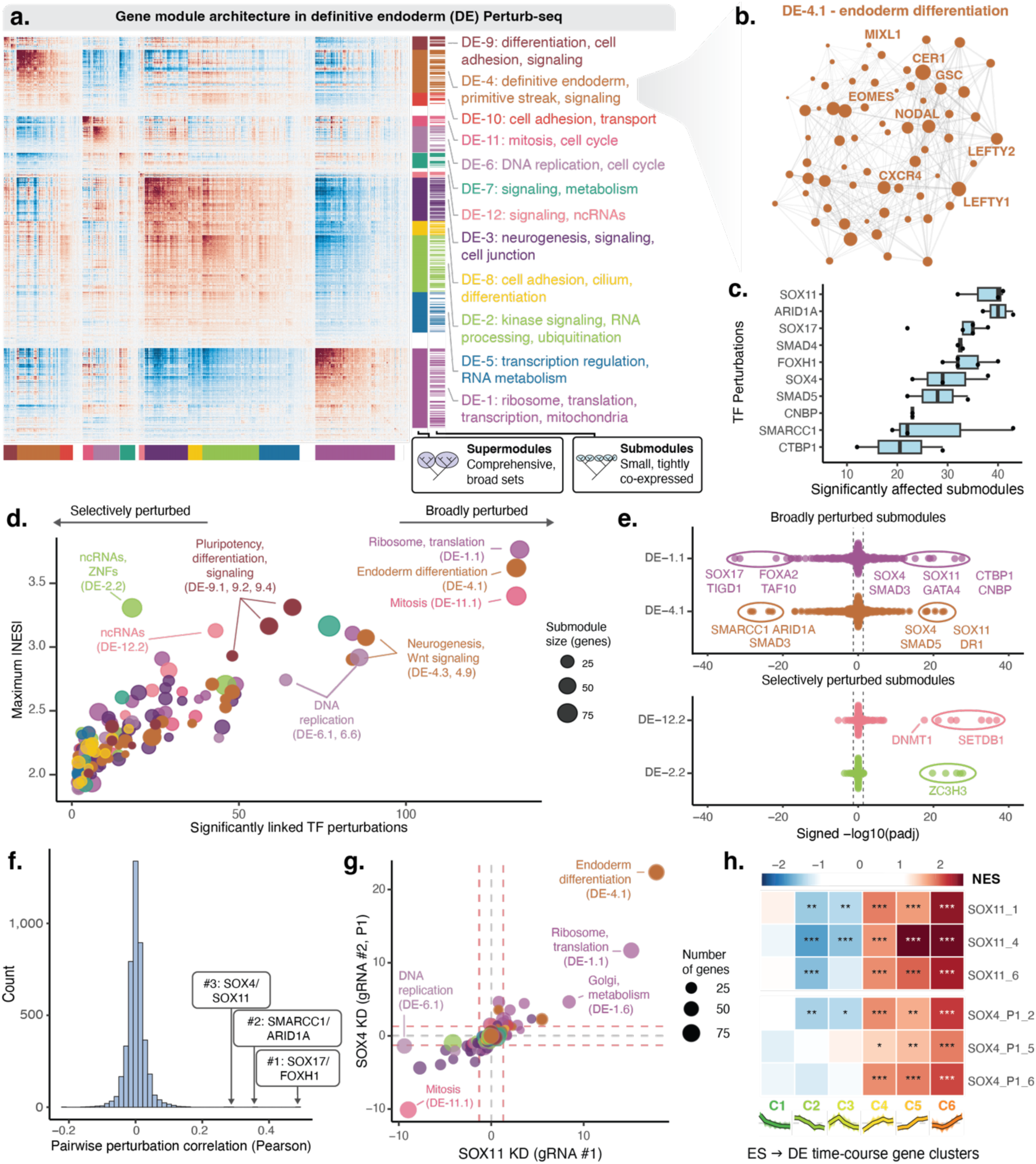
Hierarchical gene module analysis of TF perturbation effects during endoderm differentiation. **a)** Heatmap displaying hierarchically clustered pairwise gene correlations and Hotspot modules derived from the DE Perturb-seq cells. Two tiers of gene modules are defined: supermodules (n=12), defined with a large minimum cluster size; and submodules (n=292), with a small minimum cluster size and more stringent co-expression requirements. **b)** Network of genes in submodule DE-4.1 (endoderm differentiation). Core regulators are labeled. Node size and edge weight are proportional to connectivity. **c)** Top 10 TFs by number of significantly affected submodules. Boxes show distribution across each TF’s active guides, points show individual gRNAs. **d)** Scatter plot of submodule perturbation breadth (x-axis, number of significantly linked gRNAs) versus perturbation strength (y-axis, maximum |NES|), colored by supermodule. Point size is proportional to submodule gene count. **e)** Comparison of gRNA-level perturbation significance for two broadly perturbed submodules, affected by multiple TFs (DE-1.1 and DE-4.1) and two selectively perturbed submodules (DE-12.2 and DE-2.2) affected by few, specific perturbations. **f)** Distribution of pairwise Pearson correlations between perturbation profiles of TFs (averaged from gRNA-level) in the DE Perturb-seq. The top 3 outlier pairs are indicated. **g)** Submodule perturbation scores (signed -log10(padj)) across SOX11 gRNA #1 and SOX4 promoter 1 gRNA #2. Point size is proportional to module size; dashed red lines indicate significance threshold of padj < 0.05. **h)** Heatmap displaying normalized enrichment scores (NES) and p-value significance from GSEA on SOX4 and SOX11 gRNA perturbation profiles, using gene clusters defined from an unperturbed ESC-to-DE differentiation time-course. See also Figure S3 and Tables S3-6.

To map perturbation effects onto these transcriptional modules, we scored each active guide against submodules using gene set enrichment analysis (GSEA, **Table S5**). Perturbations varied considerably in their breadth, with some affecting dozens of submodules (e.g. SOX11, ARID1A, SOX17, **Figure 2c**) and others producing more restricted responses (**Figure S3c**). Conversely, submodules differed in how broadly they responded to perturbation. Notably, the endoderm differentiation submodule (DE-4.1) was amongst the most broadly affected, with numerous TF perturbations converging towards either increasing or decreasing its expression (**Figure 2d-e, Figure S3d**). Perturbations that most strongly reduced this module include established drivers of endoderm specification such as MIXL1, NODAL effectors SMAD3 and SMAD4, and BAF complex components SMARCC1 and ARID1A. SOX4 and SOX11 were among the strongest perturbations upregulating the endoderm differentiation submodule, each supported by 3 independent gRNAs (**Figure 2e**).

We next examined whether different perturbations produced similar transcriptional phenotypes. Correlations between all pairwise perturbation profiles were centered around zero, with a small number of highly correlated pairs, the strongest of which were SOX17/FOXH1, SMARCC1/ARID1A, and SOX4/SOX11 (**Figure 2f**). The first two pairs represent established functional relationships, involving regulators of endoderm specification (SOX17/FOXH1) and subunits of the BAF remodeling complex (SMARCC1/ARID1A). The third pair, SOX4 and SOX11, are SOXC-family TFs with established roles in neurogenesis^27,30,31^, but remain poorly characterized in pluripotency and endoderm differentiation. Their highly correlated transcriptional phenotypes are consistent with their overlapping functions during development^32,33^. Comparing their effects across submodules revealed coordinated upregulation of endoderm differentiation and translation genes, alongside downregulation of mitosis genes (**Figure 2g**). Using gene clusters from an independent DE differentiation time course (**Table S6**), we confirmed that SOX4 and SOX11 knockdown produce coordinated upregulation of mesendoderm and endoderm genes (**Figure 2h, Figure S3f**). We therefore focused on SOX4 and SOX11 as candidate negative regulators of endoderm-associated gene expression.

### Combined SOX4 and SOX11 loss activates mesendoderm genes in cells retaining pluripotency markers

We next examined whether SOX4 and SOX11 function redundantly, and whether they also restrain mesendoderm gene expression in the pluripotent state, where both factors are expressed at levels comparable to those in differentiating cells (**Figure S4a**). To address these questions, we generated clonal hESC lines carrying individual or combined knockouts of SOX4 and SOX11 using CRISPR-Cas9, with two clones per genotype (**Figure 3a**). Genotyping confirmed deletions at both loci (**Figure S4b**), and western blot showed loss of detectable SOX11 protein and reduction of SOX4 protein (**Figure 3b**).

**Figure 3.**
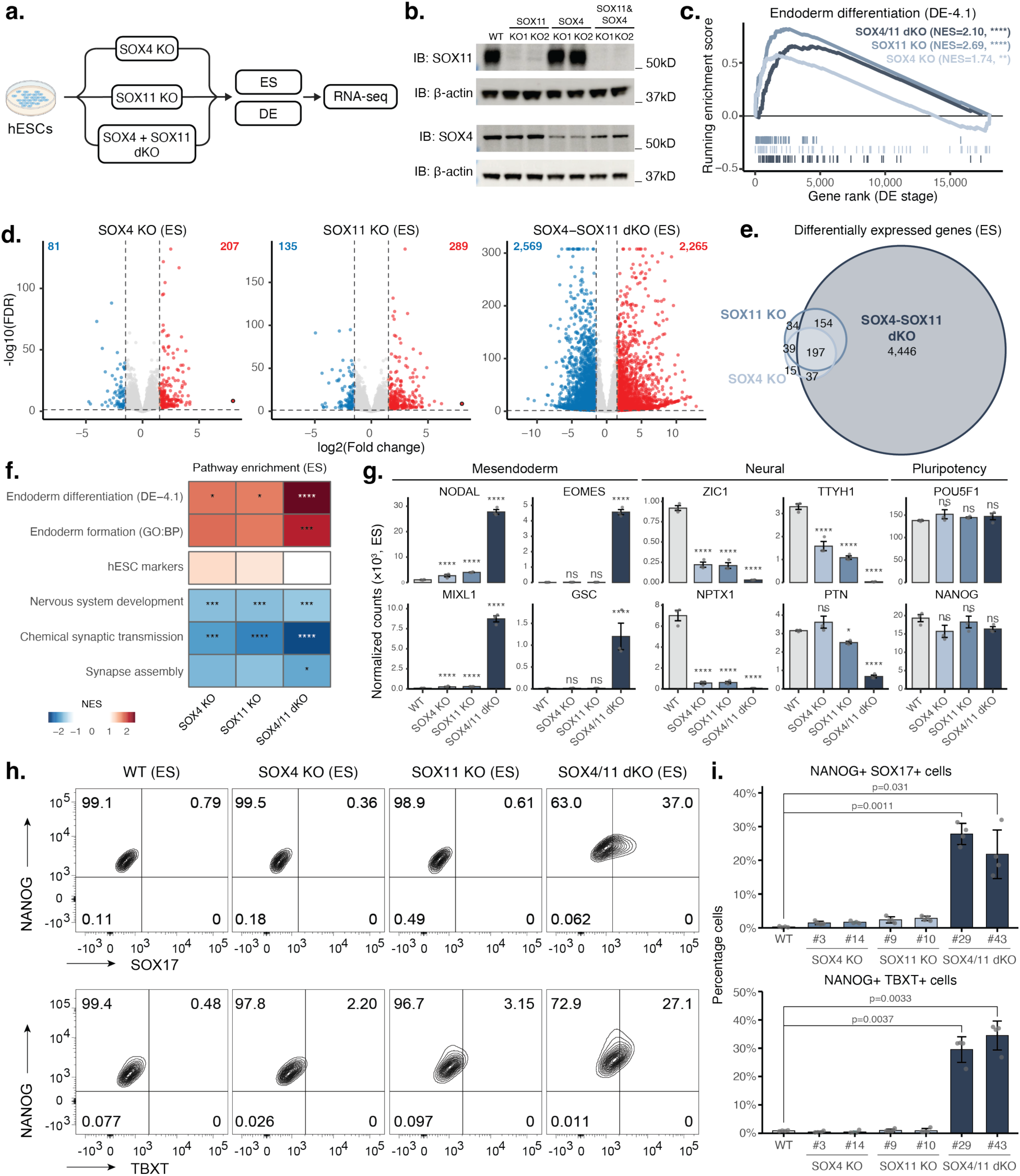
SOX4 and SOX11 redundantly sustain neural gene expression and restrain mesendoderm genes in pluripotent cells. **a)** Workflow for the generation of SOX4 KO, SOX11 KO, and SOX4/SOX11 dKO hESCs, followed by RNA-Seq at ES and DE stages. **b)** Western blot displaying SOX4, SOX11 and control beta-actin protein in wild-type, SOX11 KO, SOX4 KO and SOX4/SOX11 dKO H1 hESCs (2 clones per genotype). **c)** GSEA of endoderm differentiation submodule (DE-4.1) in SOX4 and SOX11 individual and double KO cells at the DE stage. **d)** Volcano plots of differentially expressed genes in SOX4 KO, SOX11 KO, and dKO ESCs relative to WT. Up- and down-regulated genes are marked with |log2FoldChange| > 1.5 and adjusted p-value < 0.05. **e)** Venn diagram of differentially expressed genes across the ES-stage KOs. **f)** Heatmap displaying GSEA results of endoderm, pluripotency, and neural genes in SOX4 and SOX11 individual and dKO ESCs (DE-4.1 from Hotspot, hESC markers set from MSigDB, other terms from GO:BP). **g)** Normalized expression of representative mesendoderm, neural and pluripotency markers across genotypes in hESCs. Y axis shows DESeq2 size-factor normalized counts (n=3 per genotype); bars represent mean ±SEM. Asterisks show BH-adjusted p-values versus WT (* < 0.05, ** < 0.01, *** < 0.001, **** < 0.0001; ns, not significant). **h)** Flow cytometry of NANOG versus SOX17 (top) or TBXT (bottom) in WT and KO hESCs. **i)** Quantification of the percentage of NANOG+SOX17+ and NANOG+TBXT+ hESCs across genotypes (n=2 clones per genotype, n=4 samples per clone). Bars represent mean ±SEM, p-values calculated using one-way ANOVA with Dunnett’s multiple-comparisons test (two-tailed). See also Figure S4 and Table S7.

We then profiled cells by RNA-seq in undifferentiated hESCs and following DE differentiation (**Figure S4c**). At the DE stage, SOX4 and SOX11 single and double knockout (dKO) cells upregulated the endoderm differentiation submodule, consistent with the Perturb-seq findings (**Figure 3c**). Combined SOX4 and SOX11 loss produced substantially more differentially expressed genes than either single KO at both stages (**Figure 3d, Figure S4d**). This difference was particularly pronounced in undifferentiated hESCs, where the dKO altered expression of 4,834 genes, compared with 288 and 424 in single KOs (**Figure 3d, Table S7**). Genes altered in the single KOs were largely a subset of those affected in the dKO at both stages (**Figure 3e, Figure S4e**), suggesting that SOX4 and SOX11 have overlapping regulatory functions and may compensate for each other’s loss. Furthermore, dKO hESCs also exhibited altered colony morphology and significantly reduced proliferation (**Figure S4f-g**).

Notably, SOX4 and SOX11 loss in hESCs increased mesendoderm genes while reducing neural and synaptic gene expression (**Figure 3f, Figure S4h-j**). Both effects were detectable in the single knockouts and substantially stronger in the dKO. Mesendoderm markers such as NODAL, EOMES, MIXL1 and GSC were strongly induced, while neural genes such as ZIC1, NPTX1, TTYH1 and PTN were further downregulated from an already low baseline (**Figure 3g**). By contrast, pluripotency genes showed no coordinated change in expression (**Figure 3f-g, Figure S4j**).

To determine whether mesendoderm and pluripotency markers were expressed in the same cells, we examined their co-expression by flow cytometry. While few cells in control and single KO cultures co-expressed pluripotency and mesendoderm markers, both dKO clones exhibited significant increases in the proportions of NANOG+/SOX17+ and NANOG+/TBXT+ cells relative to WT, reaching approximately 20–30% and 30–37%, respectively (**Figure 3h-i**). Thus, combined SOX4/11 loss promotes mesendoderm gene activation in cells that retain pluripotency marker expression.

### SOX4 and SOX11 support chromatin silencing machinery involved in mesendoderm restraint

We next sought to understand how SOX4 and SOX11 exert opposing effects on neural and mesendoderm gene expression. To identify candidate direct targets, we mapped SOX4 and SOX11 motifs to accessible promoters in hESCs, identifying 3,998 genes with a promoter-proximal motif. The resulting gene sets overlapped extensively between the two factors (**Figure 4a, Table S8**). Notably, SOX4/11 motif-linked genes were significantly enriched among genes downregulated, but not upregulated, in the dKO (**Figure 4b**), consistent with a role for SOX4 and SOX11 in transcriptional activation. Pathway enrichment analysis of SOX4/11 motif-linked genes revealed associations with transcriptional regulation, chromatin organization and neurogenesis (**Figure 4c**), consistent with the known functions of SOX4 and SOX11^27,34^. Among these are neural genes MARCKS, PTN, GLI3, and chromatin factors such as EZH2, CBX2 and CBX7, which are downregulated in the dKO **(Figure 4d**). The latter genes are members of silencing complexes including Polycomb repressive complexes 1 and 2 (PRC1, PRC2). Notably, SOX4 has previously been shown to directly activate EZH2 transcription in mouse mammary epithelial cells^35^. By contrast, mesendoderm genes were not enriched among genes with SOX4/11 motifs at accessible promoters. Together, these findings suggest that SOX4 and SOX11 sustain the expression of neural genes and chromatin regulators in hESCs.

**Figure 4.**
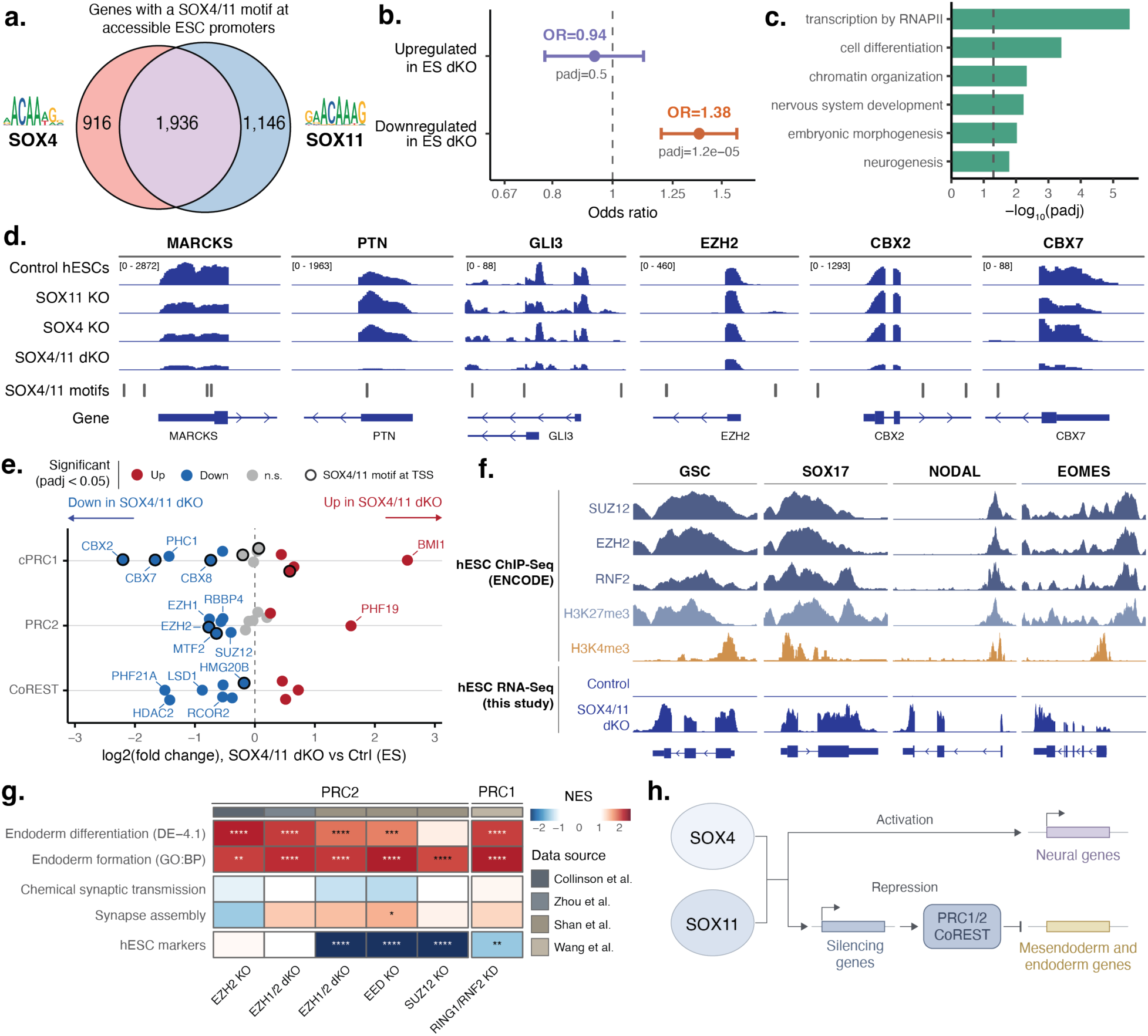
SOX4 and SOX11 maintain expression of Polycomb and other silencing factors involved in mesendoderm restraint. **a)** Venn diagram of genes with TSS-proximal SOX4/SOX11 motifs (±500bp within hESC ATAC-Seq accessible peak). **b)** Enrichment of SOX4/SOX11 motif-containing promoters among genes up- or downregulated in ES dKO cells (padj < 0.05, |log2FC| > 1.5) relative to non-differential genes. Fisher’s exact test, odds ratio with 95% CI. **c)** Gene Ontology enrichment of genes with TSS-proximal SOX4/SOX11 motifs. **d**) Genome browser snapshots of representative neural and chromatin regulator genes, including RNA-seq expression across genotypes in ES cells, and SOX4/11 motifs highlighted. **e)** Differential expression of canonical PRC1, PRC2 and CoREST genes in the ES dKO. Genes with TSS-proximal SOX4/SOX11 motifs are circled. **f)** Genome browser snapshots of representative mesendoderm genes upregulated in the SOX4/SOX11 dKO, including bulk RNA-Seq from WT and KO hESCs, plus ChIP-seq tracks for PRC1/2 components, H3K27me3, and H3K4me3 (ENCODE). **g)** Heatmap displaying GSEA results of endoderm, pluripotency, and neural genes in published PRC1 and PRC2 perturbations (DE-4.1 from Hotspot, hESC markers set from MSigDB, other terms from GO:BP). **h)** Proposed model for SOX4 and SOX11-mediated regulation of neural genes and mesendoderm genes in hESCs. See also Figure S5 and Tables S8-9.

To assess whether silencing machinery was more broadly affected, we examined additional members of PRC1/2 and the CoREST corepressor complex. Multiple components of these complexes were significantly downregulated following SOX4/11 dKO in both ES and DE cells (**Figure 4e, Figure S5a-b**). Because PRC1 and PRC2 contribute to developmental gene repression and occupy key mesendoderm loci in hESCs (**Figure 4f**), we hypothesized that their reduced expression might contribute to the mesendoderm derepression observed in the dKO. We therefore examined whether independent disruption of PRC1 or PRC2 similarly activates mesendoderm genes. Reanalysis of published RNA-seq data from PRC1 and PRC2 perturbations in hESCs confirmed the previously reported upregulation of mesendoderm and endoderm genes across studies^2,3,36,37^ (**Figure 4g, Figure S5c, Table S9**). By contrast, synaptic gene expression was not reliably reduced following perturbations to PRC2 or the PRC1 catalytic subunits RING1 and RNF2. Additionally, several perturbations activated mesendoderm genes without reducing hESC marker expression, further supporting the separability of mesendoderm derepression and pluripotency gene expression (**Figure 4g, Figure S5c**). Together, these results support a model in which SOX4 and SOX11 sustain neural gene expression and contribute to mesendoderm restraint, potentially in part through maintenance of Polycomb and other silencing machinery (**Figure 4h**).

### Developmental gene programs respond asymmetrically to regulatory perturbations in hPSCs

The opposing effects of SOX4/11 loss on mesendoderm and neural gene expression prompted us to ask whether developmental programs differ more generally in their susceptibility to regulatory perturbations. Mesendoderm derepression has also been reported following disruption of several other regulators in hPSCs^2,3,7,8,12,37–40^. To enable systematic comparisons, we derived pluripotency, mesendoderm, definitive endoderm and neuroectoderm (NE) gene sets from DE and NE differentiation RNA-seq time courses performed in parallel (**Figure 5a, Figure S6a-b**). Gene sets were defined by temporal expression patterns and lineage specificity, with mutually exclusive membership and matched sizes to enable balanced comparisons. Each set contained established markers and followed the expected trajectory, with mesendoderm genes peaking transiently around 24h, definitive endoderm and neuroectoderm genes rising progressively to 72h in their respective lineages, and pluripotency genes declining in both (**Figure 5b**, **Figure S6c, Table S10**). In undifferentiated hESCs, pluripotency genes were highly expressed, definitive endoderm genes barely detectable, and mesendoderm and neuroectoderm genes were present at similarly low median levels (**Figure 5c**) and comparably marked by bivalent histone modifications and Polycomb (**Figure 5d**), indicating that the two programs begin from comparable transcriptional and chromatin states.

**Figure 5.**
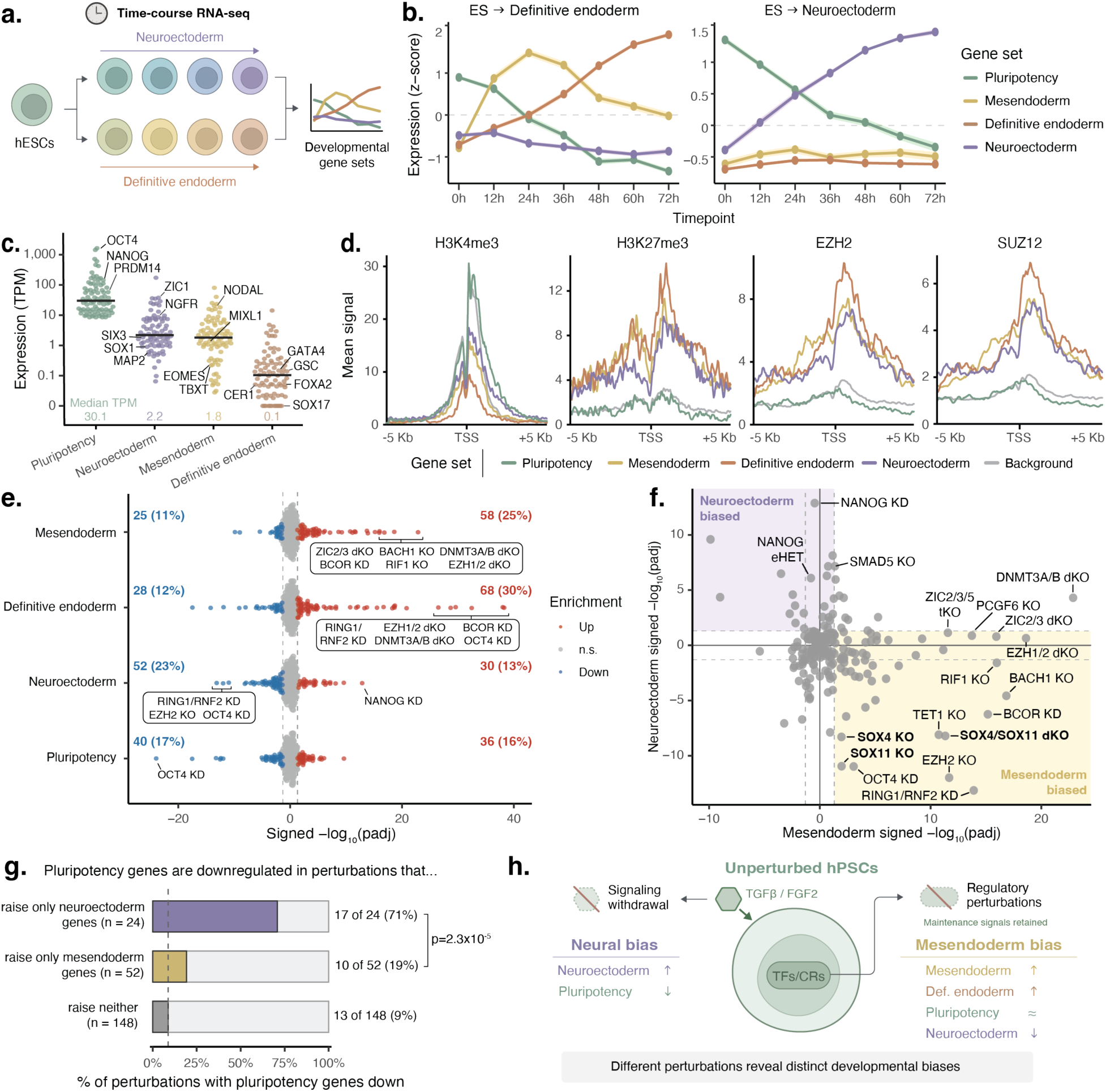
Diverse regulatory perturbations preferentially activate mesendoderm genes in hPSCs. **a)** Schematic for the derivation of developmental gene sets from parallel RNA-Seq time courses of hESC differentiation into DE and NE. **b)** Line charts displaying normalized average expression of the pluripotency, mesendoderm, definitive endoderm and neuroectoderm gene sets (n=85 genes each) across the DE and NE differentiation timecourse from pluripotency. **c)** Scatter plot displaying the expression levels (transcripts per million, TPM) of the gene sets defined in (a) in undifferentiated hESCs. **d)** Average ChIP-seq signal for H3K4me3, H3K27me3, EZH2 and SUZ12 across TSS ±5kb for genes in each gene set (data from unperturbed H1 hESCs, ENCODE). Background represents 500 randomly sampled protein-coding genes not in any lineage gene set. **e)** Scatter plot displaying the signed -log10(padj) values of 230 gene perturbations in hPSCs from ARCHS4 for the gene sets defined in (b). Colored points indicate significant enrichment results (padj < 0.05, |NES| > 1.5). **f)** Scatter plot displaying the signed - log10(padj) values of 230 gene perturbations in hPSCs from ARCHS4, plus the SOX4 and SOX11 KOs from this study, for the mesendoderm gene set (x axis) and neuroectoderm gene set (y axis). **g)** Percentage of published hPSC perturbations with downregulated pluripotency genes, among perturbations that upregulate only neuroectoderm genes, only mesendoderm genes, or neither. Gene sets were considered up- or downregulated at |NES| > 1.5 and adjusted P < 0.05. The dashed line indicates the percentage among perturbations that raise neither. The P value was calculated using a two-sided Fisher’s exact test comparing the neuroectoderm-only and mesendoderm-only groups. **h)** Conceptual model contrasting the classical neural default upon signaling withdrawal with the mesendoderm bias observed across diverse regulatory perturbations under pluripotency-maintaining conditions. Arrows summarize overall trends. See also Figure S6 and Tables S10-11.

To systematically assess the responses of these gene sets to regulatory perturbations, we next assembled a compendium of 230 published bulk RNA-seq gene perturbations in primed hPSCs maintained under pluripotency-supporting conditions, spanning multiple studies, cell lines and perturbation approaches, uniformly reprocessed through the same pipeline^41^ (**Table S11**). We then measured how each perturbation affected pluripotency, mesendoderm, definitive endoderm and neuroectoderm gene expression using GSEA. This revealed widespread mesendoderm derepression, with approximately one quarter of perturbations (58/230) resulting in significant positive enrichment of the mesendoderm gene set (**Figure 5e**). These perturbations targeted regulators spanning diverse complexes and molecular functions, including Polycomb (EZH1, EZH2, EED, SUZ12, RING1/RNF2, PCGF6, BCOR), chromatin remodeling (SMARCA4, SMARCB1), histone methylation (KMT2C), DNA demethylation (TET1), replication timing (RIF1), and transcription factors (POU5F1, BACH1, ZIC2/3). Definitive endoderm genes showed a similar pattern (68/230), suggesting that this susceptibility to activation extends beyond the mesendoderm program (**Figure S6d**). Thus, mesendoderm and endoderm gene activation is a recurrent response to disruption of diverse regulatory factors in hPSCs.

We next asked whether this widespread restraint extends to neuroectoderm. Despite similar baseline expression levels in hPSCs, neuroectoderm genes were less frequently upregulated and more frequently downregulated than mesendoderm (**Figure 5e**). This asymmetry was statistically significant using both categorical and continuous measures, across the full census and when collapsed to one value per perturbation target (**Figure S6e–f**). Indeed, many perturbations strongly activated mesendoderm genes without corresponding neuroectoderm upregulation (**Figure 5f**). Notable exceptions included NANOG KD^42^ and heterozygous deletion of a NANOG enhancer^43^, both of which significantly upregulated neuroectoderm genes, consistent with NANOG’s established role in restricting neuroectoderm differentiation^7,44,45^ (**Figure 5f**). Interestingly, the neuroectoderm set showed little overlap with the chemical synaptic transmission gene set that was strongly downregulated in SOX4/11 dKO hESCs (**Figure S6g**). Across the census, the two responded largely independently (**Figure S6h**). PCGF6 loss, previously reported to downregulate synaptic genes in hPSCs^39^, did not significantly affect our neuroectoderm gene set, whereas SOX4/11 loss downregulated both. Conversely, perturbations to Polycomb components such as EZH2 and RING1/RNF2 downregulated neuroectoderm genes without significantly affecting synaptic gene expression. These findings suggest the existence of distinct neural-associated transcriptional programs in hPSCs that respond differently to perturbation.

To further characterize the asymmetry between mesendoderm and neuroectoderm genes, we examined how frequently activation of these gene sets coincided with reduced pluripotency gene expression. Notably, selective mesendoderm activation often took place without downregulation of pluripotency genes, whereas selective neuroectoderm activation was significantly more often associated with pluripotency gene downregulation (**Figure 5g**). Together, these findings suggest that these two lineage programs are restrained differently, and that mesendoderm activation can frequently co-exist with sustained pluripotency gene expression across diverse perturbations.

Next, we asked whether our ES Perturb-seq screen could nominate additional candidate regulators contributing to mesendoderm restraint. The strongest mesendoderm-activating perturbations included SOX11, KAT2A, RCOR2, VPS72 and OCT4 (**Figure S6i**). Among these candidates, RCOR2 stood out for producing the strongest correlation with SOX11 in our screen, also featuring mesendoderm upregulation, neuroectoderm downregulation, and no significant coordinated effect on pluripotency genes (**Figure S6j-k**). RCOR2 encodes a subunit of the CoREST corepressor complex, which associates with the histone demethylase LSD1 (KDM1A) to regulate transcription^46^. Previous work similarly found that Rcor2 knockdown upregulates mesendoderm and endoderm markers such as Tbxt, Sox17 and Gata4 in mouse ESCs^46^. Our findings extend this observation to human pluripotent cells and reveal a concomitant downregulation of neuroectoderm genes. Notably, both RCOR2 and LSD1 are themselves downregulated in SOX4/11 dKO hESCs (**Figure 4e**), raising the possibility that part of the dKO phenotype may reflect reduced CoREST activity. Consistent with this, LSD1 knockdown has been reported to activate mesendoderm and endoderm genes in hESCs^40^. By contrast, KAT2A perturbation upregulated mesendoderm while also reducing pluripotency gene expression (**Figure S6l**), consistent with KAT2A’s known role in stabilizing pluripotency^47^.

Together, our findings reveal a selective vulnerability of hPSCs to mesendoderm gene activation following regulatory perturbations under pluripotency-maintaining conditions. Viewed alongside the classical neural default model^9–11^, these findings suggest that different perturbations of the pluripotent state can reveal distinct developmental biases (**Figure 5h**).

## DISCUSSION

Developmental genes in hPSCs are lowly expressed and marked by bivalent chromatin, features associated with repression and poising for activation. Despite their similar baseline states, mesendoderm and neuroectoderm genes respond differently to regulatory perturbations. Combining CRISPRi Perturb-seq of 1,983 TFs and chromatin regulators across pluripotency and endoderm differentiation with analysis of 230 published gene perturbations in hPSCs, we find that mesendoderm genes are significantly more frequently activated than neuroectoderm genes, which instead show a bias toward downregulation.

SOX4 and SOX11 provide a concrete example of this asymmetric regulation. Their combined loss in hPSCs activated mesendoderm genes and reduced neural gene expression, without coordinated downregulation of pluripotency genes. Approximately one quarter of SOX4/11 dKO hPSCs co-expressed NANOG and SOX17 proteins, compared with less than 1% of WT cells, indicating that lineage marker activation can occur in cells retaining pluripotency markers. Our data suggest that SOX4/11 sustain neural transcription while restraining mesendoderm genes, potentially in part by maintaining the expression of chromatin silencing factors such as Polycomb and CoREST. SOX4 has been reported to physically associate with EZH2 in other cellular contexts^48,49^, raising the possibility that SOX4/11 might also cooperate with silencing machinery at mesendoderm loci.

Mesendoderm activation without broad loss of pluripotency gene expression extends well beyond SOX4/11. Across our screen and the published perturbation compendium, loss of regulators with diverse molecular activities frequently activated mesendoderm genes without coordinated downregulation of pluripotency genes, whereas activation of neuroectoderm genes, which occurred less often, was more frequently accompanied by downregulation of pluripotency genes. This widespread susceptibility to mesendoderm activation suggests that its restraint depends on contributions from multiple regulatory processes, rather than solely on a small set of dedicated repressors.

Previous studies have identified endoderm- and mesoderm-biased hPSC substates that retain self-renewal capacity^50–52^. More recently, changes in bivalent chromatin have been linked to posterior epiblast-like identity and reduced neural differentiation potential in hPSCs^53^. Mesendoderm regulators have also been implicated in transcriptional heterogeneity across human iPSC lines, with GATA4, GATA6 and EOMES identified as candidate drivers of variability and Polycomb targets enriched among highly variable genes^54^. Together, these studies establish that developmental gene expression and lineage potential can vary across hPSC lines and cultures, or following manipulation of signaling pathways. Our work extends these observations to diverse regulatory perturbations, suggesting that lineage biases may arise in part from the differential susceptibility of developmental genes to derepression.

We propose that within the primed pluripotent state, mesendoderm gene expression requires more extensive restraint, whereas neuroectoderm genes may depend more heavily on positive transcriptional regulation. This distinction may arise in part from the signaling environment in which hPSCs are maintained. TGFβ/Activin/Nodal-SMAD2/3 signaling sustains pluripotency while retaining the capacity to promote mesendoderm differentiation, creating a continuing need to restrain mesendoderm gene activation^5–8^. By contrast, pluripotency-maintaining signaling opposes neuroectoderm specification^10^, reducing the need for comparable restraint. Thus, hPSCs may harbor contrasting developmental biases based on how the pluripotent state is challenged: signaling withdrawal favors neural differentiation, consistent with the classic neural default model^9–11^, while regulatory perturbations expose a selective vulnerability to mesendoderm gene activation.

More broadly, our findings indicate that developmental programs with similar basal transcriptional and chromatin features can differ substantially in their susceptibility to regulatory disruption.

### Limitations of the study

Several limitations should be considered when interpreting these findings. First, while we propose that SOX4/11 restrain mesendoderm genes in part by sustaining Polycomb and CoREST expression, they may also contribute to repression by interacting with silencing machinery at mesendoderm loci. Furthermore, the genomic binding sites of SOX4/11 in hESCs remain to be mapped. Second, while SOX4/11 loss leads to the activation of mesendoderm genes in cells retaining pluripotency markers, the capacity of these cells to undergo self-renewal remains to be tested. Third, the low basal expression of developmental genes in hESCs, combined with the limited sensitivity of single-cell RNA-seq, made it difficult to reliably compare their response to perturbation in our ES Perturb-seq data. We therefore extended this analysis to published bulk RNA-seq datasets, although this approach was limited to previously studied regulators. While differences in experimental conditions across these studies may contribute to variability across datasets, mesendoderm derepression was nonetheless observed across multiple cell lines, culture conditions and perturbation methods.

## Resource availability

### Lead contact

Requests for further information should be directed to the lead contact, Danwei Huangfu.

### Materials availability

Human pluripotent stem cell lines and gRNA plasmids generated in this study are available upon reasonable request. Any additional information is available from the lead contact upon request.

### Data and code availability

Original sequencing data has been deposited at GEO under the accession GSE347598. Data is also available on the IGVF Consortium Data Portal under the following accessions:

- ES scRNA sequencing: IGVFDS0956UUQN, IGVFDS0746MYRH, IGVFDS5934EZKT, IGVFDS3348KRMQ, IGVFDS8623ONYE, IGVFDS2940LYGK, IGVFDS2908DIHX, IGVFDS6247FKD
- ES gRNA sequencing: IGVFDS2137GIIX, IGVFDS8263ODBC, IGVFDS9550TKIZ, IGVFDS0173JYTZ, IGVFDS4608EUUL, IGVFDS3927XOZY, IGVFDS2178ZGIR, IGVFDS6962YCL
- DE scRNA sequencing: IGVFDS2129VHBD, IGVFDS4079VXPX, IGVFDS0788TUIL, IGVFDS1437XFJK, IGVFDS1403KZYV, IGVFDS1313VGHL, IGVFDS3434HGEI, IGVFDS2520ZEY
- DE gRNA sequencing: IGVFDS2661AFQU, IGVFDS1454WEUZ, IGVFDS7673CCYF, IGVFDS6182MVVF, IGVFDS0367BQIW, IGVFDS5105RAVI, IGVFDS5564SHUB, IGVFDS7765TYS

All analyses were performed using publicly available software. Code is available on GitHub: https://github.com/denis-torre/tf-perturbseq or https://doi.org/10.5281/zenodo.24838065.

## ACKNOWLEDGMENTS

We acknowledge the assistance from the following Memorial Sloan Kettering Cancer Center (MSKCC) cores: Molecular Cytogenetics, Flow Cytometry, Gene Editing & Screening, Integrated Genomics Operation, and Stem Cell Research. We thank members of D.H. and T.M.N. labs for insightful advice. This work was supported by National Institutes of Health grants U01HG012051 (to D.H.), UM1HG012654 (to D.H.), NIH DP2 GM140925 (to T.M.N.), NIH U01 HG012103 (to T.M.N.), NIH R01 HG014186 (to T.M.N.), and the NIH/NCI MSKCC Cancer Center Support Grant P30CA008748. D.T. is a Kenneth G. and Elaine A. Langone Fellow of the Damon Runyon Cancer Research Foundation (DRG-2569-25).

## AUTHOR CONTRIBUTIONS

N.Z. and D.H. conceived the study. N.Z. led the experimental design and performed most of the experiments, including Perturb-seq, generation and characterization of SOX4/11 knockouts, and contributed to data analysis and figure preparation. T.G., M.S. and J.Z. assisted with Perturb-seq, generation and validation of knockout cell lines, and sample preparation of bulk RNA-seq. K.L. supervised M.S. N.H. performed initial Perturb-seq data processing and quality control. D.M.C. processed the Perturb-seq data, performed exploratory analyses, statistical modeling of perturbation responses, and identified gene expression modules. D.T. led the downstream computational and integrative analyses, including characterization of differentiation time courses, transcriptional modules, chromatin features and published hPSC perturbations. All authors contributed to data interpretation. D.T. coordinated manuscript development, led figure preparation and assembly, and developed the online data resource. R.L. generated the neuroectoderm differentiation RNA-seq time course. D.T. wrote the manuscript with input from all authors. D.H. and T.M.N. supervised the study and acquired funding.

## METHODS

### Experimental methods

#### Cell lines and culture conditions

idCas9-KRAB *SOX17^eGFP/+^* HUES8 hESCs and iCas9 H1 were maintained in Essential 8 (E8) medium (Thermo Fisher Scientific, A1517001) on vitronectin (Thermo Fisher Scientific, A14700) pre-coated plates at 37°C with 5% CO2. For routine maintenance, cells were passaged every 3–4 days using 0.5 mM EDTA in calcium- and magnesium-free 1× DPBS for 3–5 min at room temperature to dissociate the cells. The Rho-associated protein kinase (ROCK) inhibitor Y-27632 (10 μM; Tocris Bioscience; 1254) was added to the E8 medium for the first 24h after passaging or thawing of hESCs. Medium was changed on a daily basis. Cell lines were regularly tested and confirmed to be mycoplasma free by the Memorial Sloan Kettering Cancer Center (MSKCC) Antibody & Bioresource Core Facility.

#### hESC to definitive endoderm differentiation

hESCs were dissociated with 1× TrypLE Select (Gibco, 12563029) for 4 min at room temperature, stained with Trypan Blue (Thermo Fisher Scientific, 15250061) and counted using a Countess 3 automated cell counter (Thermo Fisher Scientific), then seeded onto vitronectin-coated plates (Thermo Fisher Scientific, A14700) at a density of 0.23 × 10^5^ cells/cm^2^ in E8 medium supplemented with 10 μM Y-27632. After 24 hours, cells were washed once with DPBS and differentiated as previously described using S1/2 medium^55^: cells were treated with 100 ng/ml Activin A (Bon-Opus Biosciences; C687-1mg) for four days, and 5 µM CHIR99021 (TOCRIS; 4423) for the first day. S1/2 medium was prepared by supplementing 500 mL MCDB131 medium (Gibco, 10372019) with 5.18 mL GlutaMAX (Gibco, 35050–079), 10.36 mL 75 g/L NaHCO₃ (MilliporeSigma, S5761), 2.0 mL 45% glucose (MilliporeSigma, G8769), and 2.54 g bovine serum albumin (BSA) (LAMPIRE, 7500855).

#### Design of gRNA library

The gRNA library targeting 1,983 transcriptional regulators comprised 13,266 gRNAs. For each factor, 6 gRNAs were selected for each transcript promoter based on the design reported by Replogle et al^56^. The final library also included 19 positive-control gRNAs and six laboratory-validated gRNAs targeting GATA6. The negative-control library consisted of 600 non-targeting gRNAs and 600 gRNAs targeting olfactory genes (6 gRNAs/gene). The complete sequences and annotations of all gRNAs included in both libraries are provided in **Table S1**.

#### Oligo synthesis and library cloning

gRNA oligos were synthesized on-Chip (Agilent), PCR-amplified, and cloned into lentiGuide-10X-CS1-puro (Addgene; 212011) by the MSKCC Gene Editing & Screening Core Facility. To assess gRNA representation, the pooled plasmid library was PCR-amplified to add sequencing adapters and sequenced on an Illumina HiSeq 2500 platform. Sequencing reads were aligned to the reference gRNA library to quantify guide abundance. gRNA counts were normalized to the total number of mapped reads for each library, and library representation was assessed by examining the distribution of normalized guide counts to identify over- or under-represented gRNAs. Primer sequences are listed in **Table S12**.

#### Lentiviral library generation

The lentiviral library generation was performed as previously described^14^ with minor modifications. Briefly, HEK293T cells at 50–60% confluence in 10-cm culture dishes were co-transfected with 6 μg gRNA library plasmid, 2.4 μg of the lentiviral packaging plasmid psPAX2, and 0.6 μg of the vesicular stomatitis virus glycoprotein (VSV-G) envelope plasmid pMD2.G (Addgene plasmids 12260 and 12259, respectively) using JetPRIME transfection reagent (VWR; 89139-772) according to the manufacturer’s instructions. The culture medium was replaced 24 h after transfection, and viral supernatants were collected 72 h post-transfection and filtered through a 0.45-μm Millex™ polyethersulfone syringe filter (Millipore; SLHPR33RS). Filtered supernatants were concentrated 50-fold using Lenti-X Concentrator (Takara Bio; 631231) according to the manufacturer’s instructions and stored at −80°C until use.

#### TF perturbation screen

On Day 0, 4 × 10^6^ idCas9-KRAB SOX17-eGFP/+ HUES8 hESCs^29^ were transduced with the transcription factor (hTF) gRNA library and 1 × 10^6^ cells were transduced with the control gRNA library using 50-fold concentrated lentivirus at a multiplicity of infection (MOI) of ∼10, determined by RT-qPCR (primer sequences are listed in **Table S12**). This design was used to increase gRNA representation per cell, consistent with recent studies demonstrating the feasibility and efficiency of multiplexed Perturb-seq screens^57,58^. Cells were plated in 10-cm dishes (1 × 10^6^ cells per dish), and protamine sulfate (6 μg/mL) was added during the first 24 h post-transduction to enhance viral infection. Beginning 24 h post-transduction, cells were selected with puromycin (1 μg/mL; Sigma-Aldrich; P8833) for 3 days. dCas9-KRAB expression was induced by doxycycline (2 μg/mL; ThermoFisher Scientific; BP26535) starting on Day 1 and maintained throughout the duration of the screen. On Day 7 post-transduction, cells carrying the hTF and control libraries were pooled at a 19:1 ratio. For the embryonic stem cell (ES) screen, pooled cells were maintained in E8 medium and harvested on Day 11. For the definitive endoderm (DE) screen, pooled cells were expanded in E8 medium and subsequently differentiated to definitive endoderm for 4 days before collection on Day 14. Live single cells were isolated by fluorescence-activated cell sorting (FACS) following staining with the LIVE/DEAD™ Violet Viability/Vitality Kit (Invitrogen; L34958). Sorted cells were processed for single-cell 3′ RNA sequencing and gRNA capture using the Chromium Next GEM Single Cell 3′ HT Reagent Kit v3.1 (10x Genomics; PN-1000348) following user guide CG000418 (Rev D) from 10x Genomics. The final gene expression libraries and CRISPR screening libraries were sequenced on an Illumina NovaSeq 6000 platform.

#### Generation of clonal KO hESC lines

For each SOX gene, two gRNAs were selected based on the design described by Doench et al.^59^ and individually cloned into BsmBI-digested lentiGuide-Puro (Addgene; 52963) and lentiGuide-Blast (Addgene; 199622) vectors as previously described^60^. Two non-targeting gRNAs were similarly cloned into lentiGuide-Puro and lentiGuide-Blast to generate wild-type control cells. iCas9 H1 hESCs were seeded at a density of 1.5 × 10^5^ cells per well in 6-well plates (Thermo Fisher Scientific; 140675) and treated with doxycycline (2 μg/mL) and the ROCK inhibitor Y-27632 (10 μM) for 24 h prior to transfection. Paired gRNAs targeting the same gene, or paired non-targeting control gRNAs, were co-transfected using Lipofectamine 3000 (Invitrogen; L3000001) according to the manufacturer’s instructions with minor modifications. Briefly, each transfection reaction contained 0.5 μg of each gRNA plasmid, 5 μL P3000 reagent, and 3.75 μL Lipofectamine 3000 reagent. Following transfection, cells were maintained in culture with doxycycline (2 μg/mL) for an additional 4 days. Antibiotic selection was initiated 24 h post-transfection using puromycin (1 μg/mL; Sigma-Aldrich; P8833) and blasticidin (10 μg/mL; Thermo Fisher Scientific; R210-01) and continued for 3 days. After selection, surviving cells were seeded at clonal density (2,000 cells per 10-cm dish), and individual colonies were manually picked and expanded. Clonal genotypes were validated by genomic PCR followed by Sanger sequencing. gRNA and genotyping primer sequences are listed in **Table S12**.

#### Flow cytometry

Antibodies used for flow cytometry are listed in **Table S12**. For cell surface marker analysis, cells were dissociated and stained with LIVE/DEAD™ Fixable Violet Dead Cell Stain (Invitrogen; L34955) and the corresponding antibodies at room temperature for 15 min. For transcription factor (TF) analysis, cells were first stained with LIVE/DEAD™ Fixable Violet Dead Cell Stain for 15 min at room temperature, followed by fixation and permeabilization using Fixation/Permeabilization reagent (Invitrogen; 00-5223-56/00-5123-43). Cells were then stained with the corresponding antibodies in Permeabilization buffer (Invitrogen; 00-8333-56) for 30 min at room temperature. Flow cytometry data were acquired on a BD LSRFortessa or BD LSRII flow cytometer using BD FACSDiva software. Data analysis and figure generation were performed in FlowJo v10.

#### Time-courses of hESC to definitive endoderm and neuroectoderm differentiation

Bulk RNA-seq from unperturbed DE differentiation time-course data was downloaded from GSE213394. NE differentiation was generated as previously described^11,43^, and harvested in parallel at matching timepoints as the DE differentiation for bulk RNA-Seq.

#### RNA isolation, reverse transcription, and RT-qPCR

Total RNA was extracted using Quick-RNA MiniPrep kits (ZYMO research; R1055) following the manufacturer’s guidelines. cDNA was produced by using High Capacity cDNA Reverse Transcription Kit (Applied Biosystems; 4368817) with 1 μg of total RNA per reaction measured by Nanodrop 2000 (Thermo). RT-qPCR reaction was performed with SYBR Green Master mix (Applied Biosystems; A25742) in the QuantStudio 6 flex Real Time PCR system (Applied Biosystems). GAPDH was used as an internal control. Primers used in RT-qPCR are listed in **Table S12**.

#### Bulk RNA sequencing

After RiboGreen quantification and quality control by Agilent BioAnalyzer, 500ng of total RNA with RIN values of 8.2-10 underwent polyA selection and TruSeq library preparation according to instructions provided by Illumina (TruSeq Stranded mRNA LT Kit; RS-122-2102), with 8 cycles of PCR. Samples were barcoded and run on a HiSeq 4000 or NovaSeq 6000 platform in a PE100 run, using the HiSeq 3000/4000 SBS Kit or NovaSeq 6000 SP or S2 Reagent Kit (100 Cycles) (Illumina).

#### Western blotting

Cells were washed once with cold PBS and lysed in 1× Cell Lysis Buffer (Cell Signaling Technology; 9803) supplemented with 1× Protease/Phosphatase Inhibitor Cocktail (Cell Signaling Technology; 5872) on ice for 30 min. Cell lysates were clarified by centrifugation at 14,000 × g for 15 min at 4°C. Protein concentrations were determined using Quick Start Bradford Protein Assay (Bio-Rad; 5000201). Equal amounts of protein were separated on Nupage 4–12% Bis-Tris Protein gels (Invitrogen; NP0335BOX) and transferred onto PVDF membranes (Invitrogen; LC2002) using wet transfer. Membranes were blocked with 5% non-fat milk in PBST for 30 min at room temperature and incubated with primary antibodies overnight at 4°C, followed by HRP-conjugated secondary antibodies for 30 min at room temperature. Protein bands were detected using Pierce ECL Western Blotting Substrate (Thermo Scientific; 32106). Antibodies used for western blotting are listed in **Table S12**.

### Computational methods

#### 10X data processing

Raw sequencing reads were processed using 10X Genomics Cell Ranger^61^ (v8.0.0). Each sample was aligned and quantified against the human reference genome GRCh38 and reference GRCh38-2024-A with default parameters (intron counting turned on). CRISPR gRNA counts were quantified using a feature reference built from the gRNA library sequences.

#### Guide assignment and cell filtering

From the aggregated filtered feature–barcode matrices: gene and guide UMI counts for ∼191,000 cells in DE and ∼133,000 in ES, with eight GEM groups (10X lanes) per cell type. A guide was assigned to a cell if it has 5 or more UMIs, the cutoff of Southard et al.^62^, giving a binary cells × guides design matrix. Cells with 1 to 14 guides were kept; barcodes with no guide and cells with 15 or more guides were discarded. All non-targeting guides and guides against non-expressed loci were pooled into one control perturbation. Cells carrying a control guide together with a targeting or positive-control guide were discarded. Lane depth was then equalized based on Replogle et al.^56^: each cell’s UMI total was divided by the ratio of the mean control-cell total in its lane to the mean over all lanes. We kept cells with at least 2,000 adjusted UMIs and less than 11% mitochondrial UMIs, and dropped genes without counts in these cells.

#### Gene filtering

Genes were filtered on their detection rate per guide. For each guide with at least 10 cells (∼12,000 per arm), we computed the fraction of its cells with at least one UMI of each gene, and kept genes detected in at least 20% of the cells of at least 100 guides. All later steps use this gene set unless stated otherwise.

#### Cell-cycle scores

S and G2/M scores and phases were assigned with the score_genes_cell_cycle function from scanpy (v1.11.0)^63^ on the raw counts, with the gene lists of Tirosh et al.^64^, and used only to relate guide load to proliferation.

#### Normalization relative to control cells

Expression was normalized relative to control cells within each GEM group, as in previous Perturb-seq studies^56,65,66^. Cells were scaled to the median UMI of control cells, and each gene was then z-scored within each GEM group by the mean and standard deviation of the controls in the GEM group. Each value is thus how far a cell deviates from what control cells look like for that gene, in units of the natural variability of control cells.

#### On-target knockdown

Knockdown was measured for each guide as the ratio of the mean raw UMI count of its target gene in cells carrying the guide to that in control cells^56^; a ratio of 0.25 corresponds to 75% knockdown, and ratios are shown as the percentage of target mRNA remaining. It was computed for guides whose target passed the detection filter and averaged more than 0.1 UMIs per control cell, for all guides and for the active guides defined below.

#### Estimating guide effects by linear regression

Guide effects were estimated jointly by multiple linear regression, following Southard et al.^62^. The design matrix was binary for the presence of each guide in each cell, with one column per guide present in at least one cell and one for the pooled control, and no intercept. The response was the control-normalised expression of the retained genes, fitted for all genes at once by least squares (scipy.linalg.lstsq, SciPy^67^ v1.12.0). Each coefficient is the deviation of a gene from control cells attributable to a guide, in units of control variability, after accounting for the other guides in the same cells. Significance was assessed with two-sided t-tests on the coefficients and corrected across all retained genes within each guide by the Benjamini–Hochberg procedure^68^; a guide’s differentially expressed genes are those at FDR < 0.05.

#### Identifying active guides by clustering

A guide was considered active only if its transcriptome-wide effect was reproduced by an independent guide against the same gene, the clustering approach from Southard et al^62^. On-target coefficients were excluded when calculating guide–guide correlations for active-guide identification. From the coefficient matrix (guides × genes, control column removed, on-target gene masked) we computed the NaN-aware guide–guide Pearson correlation matrix R with nancorrmp (version 0.23)^69^, and clustered the guides by average linkage on the distance D = 1 − R (scipy.cluster.hierarchy). Inconsistency coefficients were computed for the linkage (inconsistent(Z, d = 5)) and the tree was cut with fcluster at inconsistency thresholds from 0.5 to 3.0 in steps of 0.1. At each threshold, a gene was called active if at least two of its guides fell in the same cluster, and those guides were called active. The full membership of each such cluster was kept, as it often included guides against other genes with similar effects, and a gene whose guides split across several clusters received one numbered cluster per phenotype. The threshold was chosen by inspecting how the number of active guides, the total membership of their clusters and the number of split genes grew with it; 1.5 was used for both arms. Correlations among active guides are Pearson correlations of their complete, unmasked coefficient profiles over all retained genes, ordered by average-linkage clustering on 1 − r.

#### Gene modules with Hotspot

To find genes that vary together across perturbations, Hotspot (hotspotsc version 1.1.1)^28^ was run on the DE cells carrying at least one active guide (control cells excluded). Hotspot scores each gene for local autocorrelation on a cell–cell nearest-neighbor graph and clusters the autocorrelated genes by their pairwise local correlations. The latent embedding was a 100-component PCA of the z-normalized to controls within GEM group expression (as explained in normalization method) of all retained genes (svd_solver = ‘arpack’). KNN was built with n_neighbors = 30, exact neighbors and unweighted edges. Total UMIs per cell as size factor. Genes with significant autocorrelation (FDR < 0.05) were kept and their pairwise local-correlation Z-scores computed. Modules were defined from this Z-score matrix at two resolutions with Hotspot’s create_modules: supermodules, with at least 250 genes per module and core_only = FALSE, and submodules, with at least 10 genes per module and core_only = TRUE. Supermodule and submodule assignments were then merged by shared gene membership and renamed by decreasing size. One additional group of 152 genes with strong pairwise local correlations fell below the 250-gene minimum and was retained as a separate supermodule (DE-12). Pathway enrichment was performed using gProfiler2^70,71^ (v0.2.3) against Gene Ontology^72^ terms using the full module table as background. To link perturbations to gene modules, gene set enrichment analysis was performed independently for each active gRNA’s using fgsea^73,74^ (v1.28.0), ranking genes by regression coefficient (minSize = 9, maxSize = 5000, eps = 0).

#### Developmental gene clusters

Prior to clustering, the count matrix for the ESC to DE timecourse was pre-filtered to genes with at least 10 counts in at least 6 samples, variance-stabilizing transformed using DESeq2^75^ (v1.42.0), and restricted to the top 30% most variable genes. Mean expression per timepoint was computed for each retained gene and z-scored across timepoints. Soft clustering was then performed on the resulting per-gene temporal profiles using Mfuzz^76^ (v2.62.0). k = 6 was selected for downstream analysis. Cluster IDs were relabeled in temporal order (cluster 1 = earliest-peaking centroid, cluster 6 = latest), and each gene was assigned to the single cluster in which it had its highest membership score. For GSEA (Figure 2h), in order to standardize gene set size, the top 300 genes per cluster by membership score were taken.

#### Bulk RNA-seq analysis

For bulk RNA-seq, transcript quantification was performed using kallisto^77^ (v0.52.0) with the parameters --rf-stranded -b 30, against an index built with kb-python^78^ (v0.30.2) kb ref from the Ensembl GRCh38 release 112^79^ primary assembly and annotation. Transcript-level quantifications were imported into R using tximport^80^ (v1.30.0) and summarized to gene level, and a DESeqDataSet was constructed per dataset using DESeq2 (v1.42.0). Genes with fewer than 10 total counts across all samples were removed. Following differential gene expression analysis, shrunken log2 fold changes were calculated using the ashr^81^ shrinkage estimator. Genes were considered differentially expressed at an absolute shrunken log2 fold change greater than 1.5 and an adjusted p-value below 0.05. Gene set enrichment analysis was performed on each differential expression comparison using fgsea (v1.28.0) GSEA, ranking genes by shrunken log2 fold change. The BHATTACHARYA_EMBRYONIC_STEM_CELL gene set^82^ was derived from MSigDB^83^ C2, retrieved via msigdbr^84^ v25.1.1. Variance-stabilized expression values (VST, blind = FALSE) were used for principal component analysis.

#### ATAC-Seq processing and motif analysis

ATAC-seq data from an ESC-to-DE time-course previously generated in our lab (BioProject PRJNA880827) underwent adapter trimming using Trim Galore^85^ (v0.6.10, wrapping Cutadapt^86^ v5.1) with --paired, and read quality was assessed with FastQC^87^ (v0.12.1) and aggregated with MultiQC^88^ (v1.29). Trimmed reads were aligned to the human reference genome (Ensembl GRCh38 soft-masked primary assembly) using Bowtie2^89^ (v2.5.4) in paired-end mode with --very-sensitive sensitivity, a maximum fragment length of 1000 bp (-X 1000), and discarding unaligned, mixed and discordant alignments (--no-mixed --no-discordant --no-unal). Alignments were converted to BAM format and sorted using SAMtools^90^ (v1.22.1). Duplicate reads were marked with Picard^91^ MarkDuplicates (v3.4.0) (REMOVE_DUPLICATES=false, ASSUME_SORTED=true). BAM files were filtered using Sambamba^92^ (v1.0.1) to remove unmapped reads, duplicates, secondary and supplementary alignments, improperly paired reads, and reads with mapping quality < 30, retaining only reads mapping to chromosomes 1–22, X, and Y; reads overlapping ENCODE blacklist regions^93^ (hg38-blacklist.v2) were then removed using BEDTools^94^ (v2.31.1) intersect. Normalized signal tracks (bigWig format) were generated from filtered BAM files using deepTools^95^ (v3.5.6) bamCoverage with RPGC normalization (effective genome size = 2,913,022,398), a bin size of 10 bp, and skipping non-covered regions. Replicate bigWig tracks were subsequently averaged per sample using deepTools bigwigAverage. Filtered BAM files were sorted by read name using SAMtools, and peaks were called jointly across replicate BAMs for each timepoint using Genrich^96^ (v0.6.1, https://github.com/jsh58/Genrich) in ATAC-seq mode (-j) with a q-value threshold of 0.01. SOX4 and SOX11 motif occurrences were identified in ESC ATAC-seq peaks using TOBIAS^97^ (v0.17.2). Filtered BAM files from the four ESC replicates were merged using SAMtools (v1.22.1), Tn5 insertion bias was corrected with ATACorrect, and footprint scores were calculated with FootprintScores. Motif occurrences within the consensus peak set were then identified with BINDetect using the JASPAR 2024^98^ CORE vertebrate non-redundant motifs (motif p-value < 1 × 10⁻⁴). Genes were considered as candidate SOX4/11 targets if their promoter was located within an accessible peak and within ±500 bp of a SOX4/11 motif.

#### ENCODE ChIP-seq data

hESC ChIP-seq data displayed in Figure 4f was downloaded from the ENCODE portal^99^ from the following accessions: SUZ12 (ENCFF090OSN), EZH2 (ENCFF109KCQ), RNF2 (ENCFF810HHS), H3K27me3 (ENCFF927FVH), H3K4me3 (ENCFF679CGB). All tracks were generated from H1 hESC lines mapped to the human genome assembly GRCh38. Bigwig files contain signal p-value as determined by the ENCODE processing pipeline.

#### Lineage gene set definition

Lineage gene sets were derived from definitive endoderm (DE) and neuroectoderm (NE) differentiation time courses initiated in parallel from undifferentiated hESCs and sampled at 12, 24, 36, 48, 60 and 72 hours, with the undifferentiated samples serving as a shared 0h baseline. Counts were combined and fitted with a single DESeq2 model (∼ condition), retaining genes with at least 10 counts in at least three samples. At each timepoint, each series was compared with the baseline, and DE was compared directly with NE to measure lineage specificity. Only protein-coding genes with a gene symbol were considered, and pseudogenes were removed. Members of six MSigDB Hallmark collections (unfolded protein response, TNFα signaling via NF-κB, mTORC1 signaling, MYC targets V1 and V2, and oxidative phosphorylation), retrieved with msigdbr (v25.1.1), and the metallothioneins (MT1 family and MT2A) were excluded, in order to remove cellular stress and altered growth responses that might be induced by perturbations regardless of lineage.

For each series, a gene was called induced if it rose more than 2-fold over baseline (padj < 0.05) at any timepoint. Its onset was the first timepoint of induction, and its peak was the largest fold change. Its specificity was the DE-versus-NE fold change at the peak timepoint. Induced genes with a peak expression of ≥10 TPM, a ≥2-fold rise in at least two replicates at the peak, and ≥2-fold specificity (padj < 0.05) were then classified into gene sets based on their expression profiles over time. Mesendoderm genes were defined as follows: induced by 24h during definitive endoderm differentiation, peaking by 36h, and falling more than 2-fold from that peak by 72h. Definitive endoderm and neuroectoderm genes were defined as follows: induced by 48h in DE or NE respectively, and remaining within 2-fold of their peak at 72h. Genes qualifying in both series were assigned to the series in which they were more specific. Pluripotency genes were defined as follows: not induced in either series, reduced more than 2-fold at 72h in both (padj < 0.05), expressed at ≥10 TPM at baseline, and not members of the Hallmark E2F target or G2M checkpoint sets. Lineage genes were ranked by the sum of their peak fold change and specificity, and pluripotency genes by their mean loss at 72h across the two differentiation time-courses, with each capped at log2FC of 5 to limit the influence of outliers. The top 85 genes of each set were kept, and the gene sets are mutually exclusive.

#### Reanalysis of published hPSC gene perturbations

To assess the response of the lineage gene sets to published perturbations in hPSCs, a census of knockdown or knockout experiments in human pluripotent stem cells was assembled from ARCHS4^41^ (human gene expression matrix v2.7). Samples were first filtered to undifferentiated, primed hESC and iPSC samples on the basis of their GEO metadata, and any sample confirmed as a series member in GEO but absent from ARCHS4 was recovered with kallisto (v0.46.1) against the Ensembl 107 cDNA and ncRNA index used to build ARCHS4. Within each series, samples were classified as perturbation or control, and series retaining fewer than three samples or no identifiable perturbation were discarded. The remaining series were manually reviewed, and each curated sample grouping, perturbation–control comparison and perturbation annotation (target gene, perturbation type, cell context) was recorded in a per-series review file. Comparisons annotated as loss-of-function in primed cells were retained, yielding 230 perturbations. Gene-level counts were taken directly from the ARCHS4 expression matrix, except for series in which any sample was absent from ARCHS4 or had a reported mapping rate below 30%, which were instead reprocessed from raw reads. Differential expression was computed per comparison with DESeq2 (v1.42.0), retaining genes with at least 10 counts in at least as many samples as the smaller arm. Gene set enrichment analysis of each perturbation against the four lineage gene sets was performed using fgsea (v1.28.0), ranking genes by shrunken log2 fold change with a minimum set size of 9, a maximum of 5,000 and Monte Carlo estimation (eps = 0).

To test whether published perturbations preferentially upregulate mesendoderm over neuroectoderm genes, two complementary tests were applied. In the categorical test, a gene set was considered upregulated at NES > 1.5 and adjusted P < 0.05, and the number of perturbations upregulating only the mesendoderm set was compared to the number upregulating only the neuroectoderm set using an exact McNemar test. In the continuous test, the rank-biserial correlation of each gene set against all other ranked genes was computed per perturbation. The difference between the mesendoderm and neuroectoderm correlations was tested against zero using a Wilcoxon signed-rank test, with the Hodges–Lehmann estimate reported as effect size. As a control, the same estimate was computed for 1,000 pairs of random gene sets matched to the two lineage sets on expression and fold-change variance. To account for genes targeted in multiple perturbations, both tests were repeated after collapsing perturbations with identical target genes into a single entry; a gene set was considered upregulated for a target if it was upregulated in at least half of its perturbations, and the median rank-biserial difference across its perturbations was used.

## TABLE S

- **Table S1. gRNA library and sequences, related to Figure 1**.
- **Table S2. Active gRNAs and on-target knockdown efficiency, related to Figure 1**.
- **Table S3. Gene assignments to Hotspot supermodules and submodules in DE Perturb-seq data, related to Figure 2**.
- **Table S4. Gene Ontology enrichment of Hotspot gene modules, related to Figure 2**. g:Profiler enrichment of DE supermodules and submodules (Table S3) for GO biological process, cellular component and molecular function terms. The table lists terms with adjusted p<0.05 and ≤500 annotated genes, up to 20 per module and category.
- Table S5. Associations between gRNAs and hotspot submodules, related to Figure **2**. Gene set enrichment analysis (fgsea) of each DE-active gRNA’s regression coefficients against the DE Hotspot submodules (Table S3). The table lists significant gRNA–submodule pairs (BH-adjusted p < 0.05). A positive NES means submodule genes are upregulated by the perturbation, and a negative NES means they are downregulated.
- **Table S6. Developmental gene clusters from an unperturbed ESC to DE time-course, related to Figure 2**. mfuzz soft clustering (k = 6) of the 30% most variable genes across a bulk RNA-seq time course of DE differentiation. Clusters are numbered by when their expression peaks, from cluster_1 (ESC) to cluster_6 (72 h). The membership score is each gene’s fuzzy membership in its assigned cluster.
- **Table S7. Differential gene expression in SOX4, SOX11 and SOX4/SOX11 double knockout hESCs and definitive endoderm cells, related to Figure 3**. DESeq2 results for each knockout versus control, at the ESC and DE stages, fitted separately for each stage.
- **Table S8. Genes with SOX4/SOX11 motifs at accessible promoters in hESCs related to Figure 4**. Genes with at least one SOX4 (JASPAR MA0867.3) or SOX11 (MA0869.3) motif within ±500 bp of a transcription start site that overlaps an hESC ATAC-seq peak.
- **Table S9. Differential expression and gene set enrichment analysis of published Polycomb perturbations in hESCs, related to Figure 4**. Differential expression (DESeq2 tab) and GSEA (GSEA tab) for published PRC1 and PRC2 perturbations in hESCs, with each perturbation compared with its control.
- **Table S10. Developmental gene sets for pluripotency, mesendoderm, definitive endoderm, and neuroectoderm, related to Figure 5**.
- **Table S11. Gene set enrichment analysis for developmental gene sets across published hPSC perturbations, related to Figure 5**. GSEA of the four developmental gene sets (Table S10) for 230 published RNA-seq perturbations in primed hPSCs, and for SOX4/SOX11 KO hESCs from this study. Each row is one comparison and gene set, with study and sample details.
- **Table S12. Antibodies and primers used in this study.**

---

**Figure S1.**
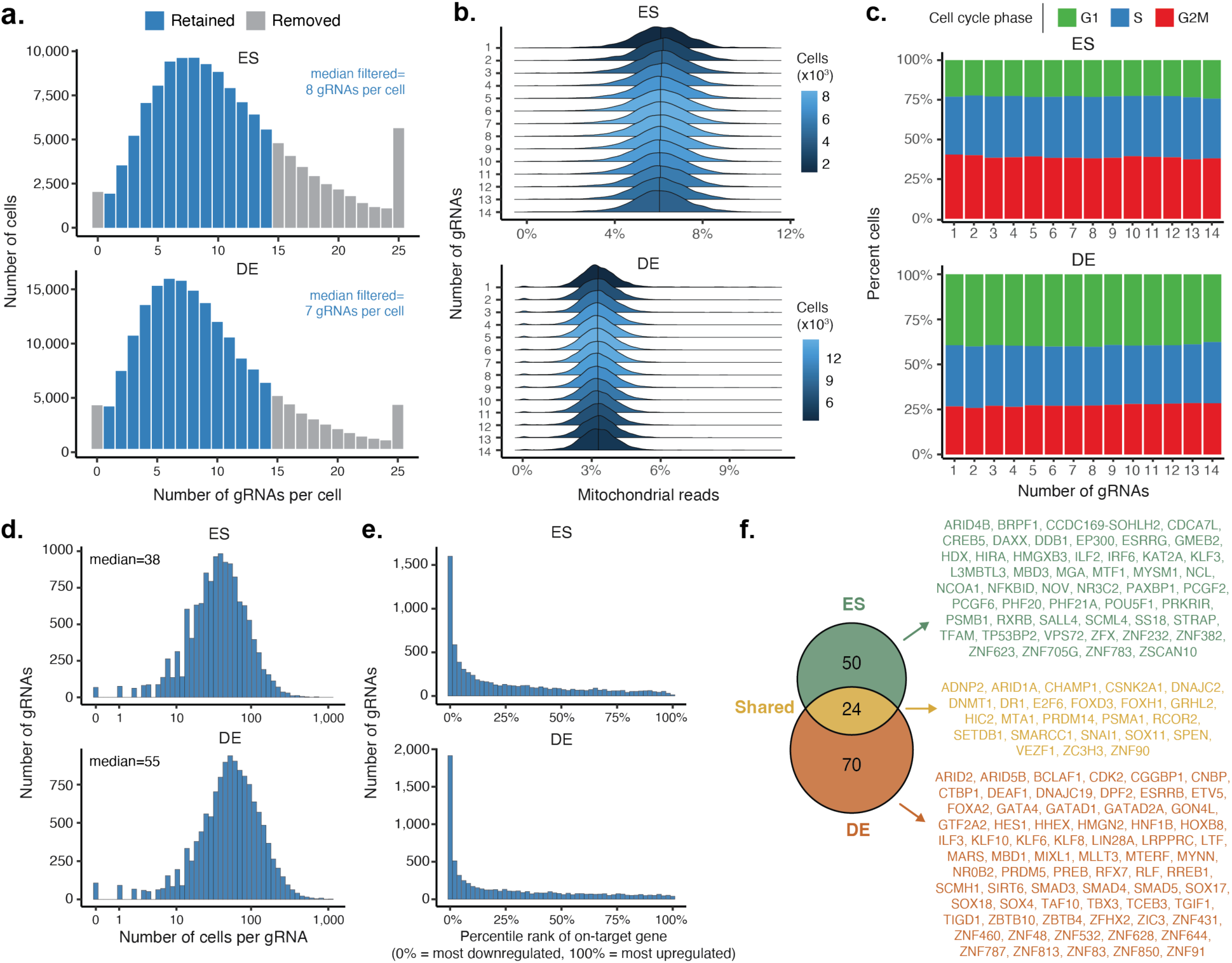
Processing and quality control of ES and DE Perturb-seq. **a)** Distribution of number of gRNAs detected per cell in the ES and DE Perturb-seq datasets. Blue indicates retained cells, grey indicates cells removed from the datasets. **b)** Distribution of mitochondrial read fractions in cells, grouped by number of gRNAs, in the ES and DE Perturb-seq datasets. **c)** Percentage of cell cycle phase assignments to cells, grouped by number of gRNAs. Phase prediction generated using scanpy. **d)** Distribution of the number of cells per gRNA in the ES and DE Perturb-seq datasets. **e)** Distribution of the percentile rank of on-target gene KD effects, as determined by regression. **f)** Venn diagram displaying the number of unique TFs with active guides in ES and DE Perturb-seq, including the unique TF names for each group.

**Figure S2.**
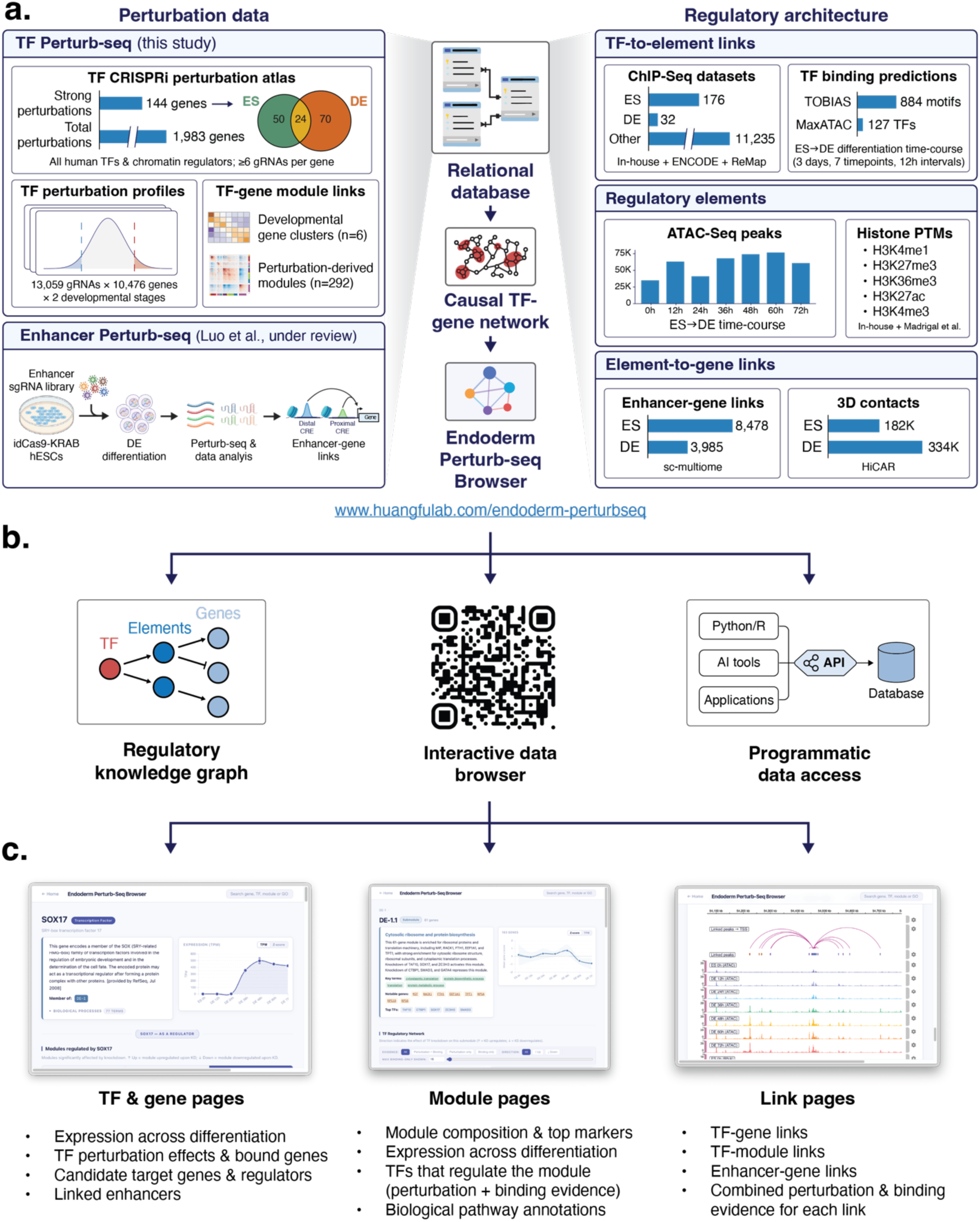
The endoderm Perturb-seq database: an integrated regulatory resource for understanding gene regulation in early human development. a) Overview of the data integrated in the endoderm Perturb-seq database. b) Components of the integrated resource, including a TF regulatory knowledge graph, interactive web portal and API. c) Examples of TF/gene, gene module and regulatory-link pages in the interactive browser

**Figure S3.**
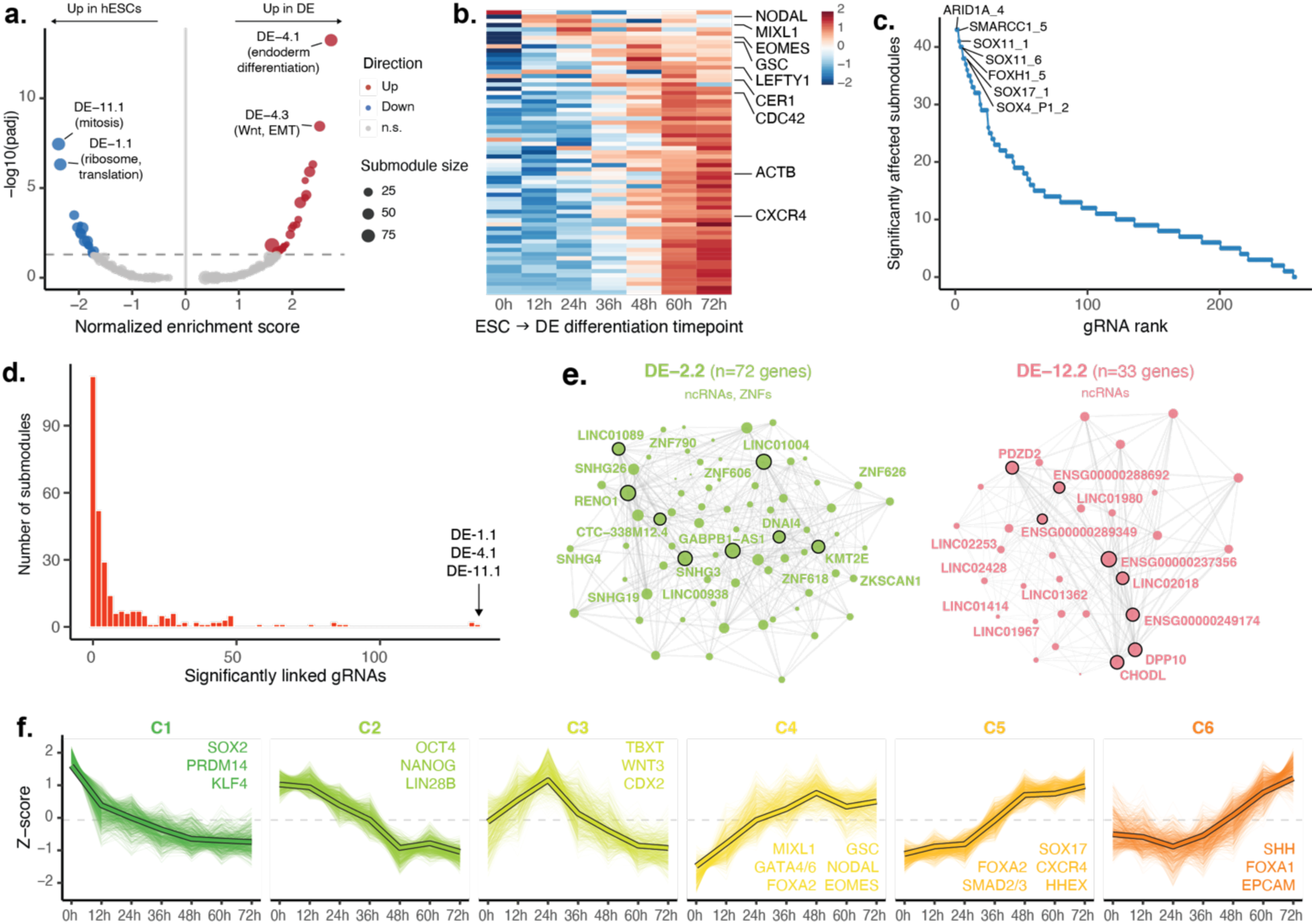
Characterization of gene modules and perturbation responses during endoderm differentiation. **a)** GSEA of DE Perturb-seq modules against genes ranked by differential expression between hESCs and unperturbed definitive endoderm cells. **b)** Heatmap of gene expression values of genes in submodule DE-4.1 across the unperturbed ESC to DE differentiation time-course. Colors indicate row-scaled average expression (z-scores), with representative genes labeled. **c)** Ranking of active gRNAs by number of significantly affected submodules in DE. **d)** Number of significantly linked gRNAs across submodules in DE. **e)** Network diagrams of genes in submodules DE-2.2 (ncRNAs, ZNFs) and DE-12.2 (ncRNAs). Node size and edge weight are proportional to connectivity. **f)** Temporal expression profiles of six developmental gene clusters derived from an unperturbed DE differentiation RNA-Seq time-course. Representative developmental genes are highlighted for each cluster.

**Figure S4.**
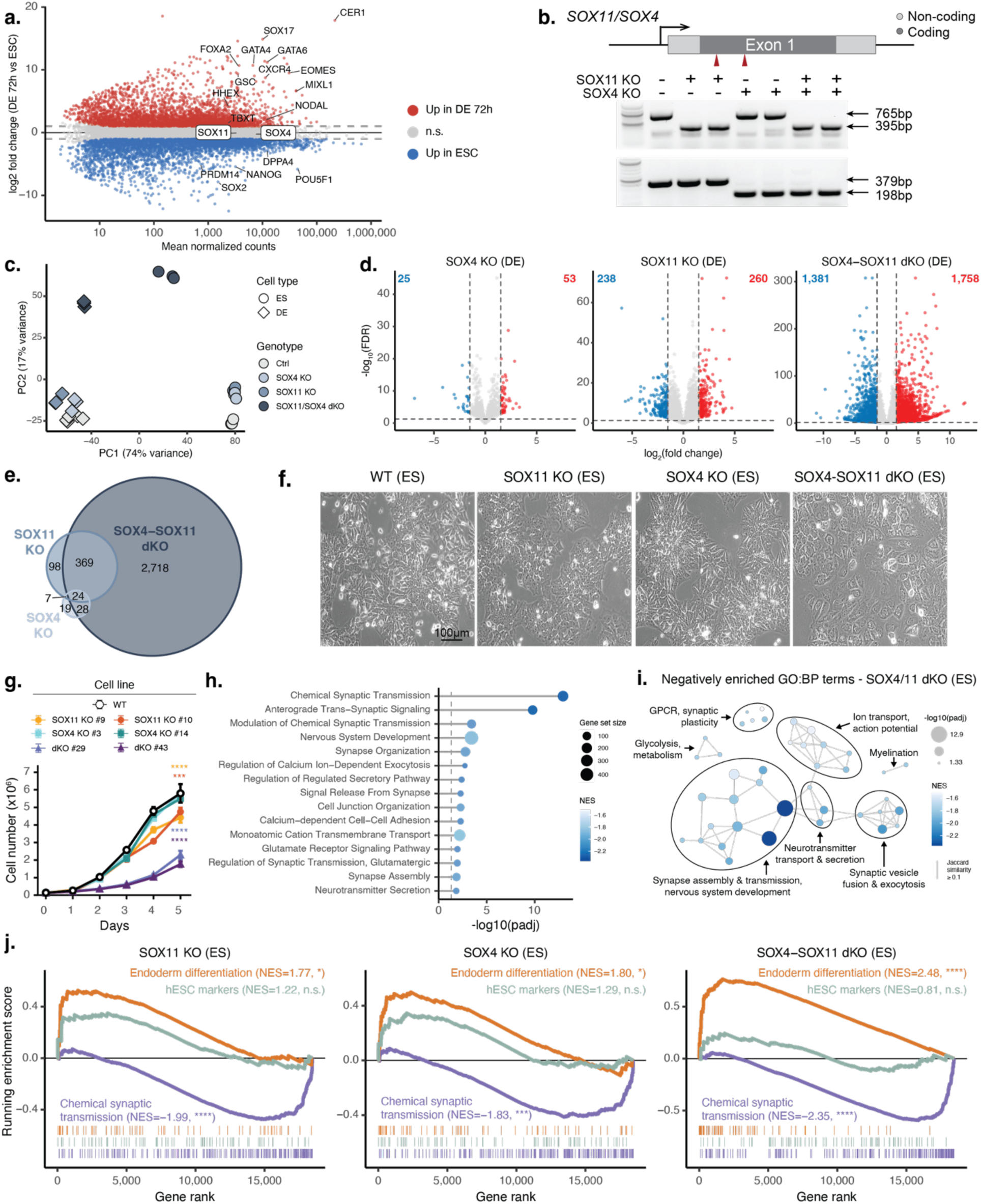
Generation and functional characterization of SOX4/11 single and double-knockout ES and DE cells. **a)** Differential gene expression between unperturbed ES and DE cells. SOX4, SOX11 and representative ES and DE markers are highlighted. **b)** Genomic PCR genotyping of the SOX4 and SOX11 loci in wild-type, SOX4 KO, SOX11 KO and SOX4/SOX11 dKO iCas9 H1 hESCs (2 clones per genotype). **c)** PCA of bulk RNA-Seq samples for control, SOX4 KO, SOX11 KO, and SOX4/SOX11 dKO cells at the ES and DE stages. **d)** Volcano plots displaying log2(fold change) and -log10(FDR) of SOX4 KO, SOX11 KO, and SOX4/SOX11 dKO cells at the DE stage, compared to controls. Up- and down-regulated genes are marked with |log2FoldChange| > 1.5 and adjusted p-value < 0.05. **e)** Venn diagram of differentially expressed genes across the DE-stage SOX4/11 individual and dKOs**. f)** Morphology of WT and KO ESCs. **g)** Growth curves for WT and KO lines at the ES stage. Each point is n = 4 biological replicates, bars represent mean ± SD. Statistical significance assessed using one-way ANOVA with Dunnett’s multiple-comparisons test (two-tailed). P-values for d5 versus WT: SOX11 clone #9: p = 2.9 × 10⁻⁶, SOX11 clone #10: p = 1.4 × 10⁻⁴ (***), SOX4 clone #3: p > 0.99 (ns), SOX4 clone #14: p = 0.49 (ns), SOX4/11 dKO clones #29 and #43: p < 0.0001 (****). **h)** Lollipop chart displaying the -log10(FDR), normalized enrichment score, and gene set size of the top 15 negatively enriched GO:BP terms, ranked by adjusted p-value, in ES dKO cells versus control. **i)** Network diagram of GO:BP terms with significant negative enrichment (NES < -1.5, FDR < 0.05 from GSEA) in SOX4/SOX11 dKO hESCs versus control. Every node is a GO term, colored by NES and size is proportional to -log10(FDR) of enrichment. Edges represent nodes with overlapping genes (Jaccard index > 0.1). **j)** GSEA bridge plot of endoderm differentiation submodule (DE-4.1), hESC markers (Bhattacharya MSigDB gene set) and chemical synaptic transmission (GO:BP) terms in SOX11 KO, SOX4 KO, and SOX4/SOX11 dKO hESCs versus control.

**Figure S5.**
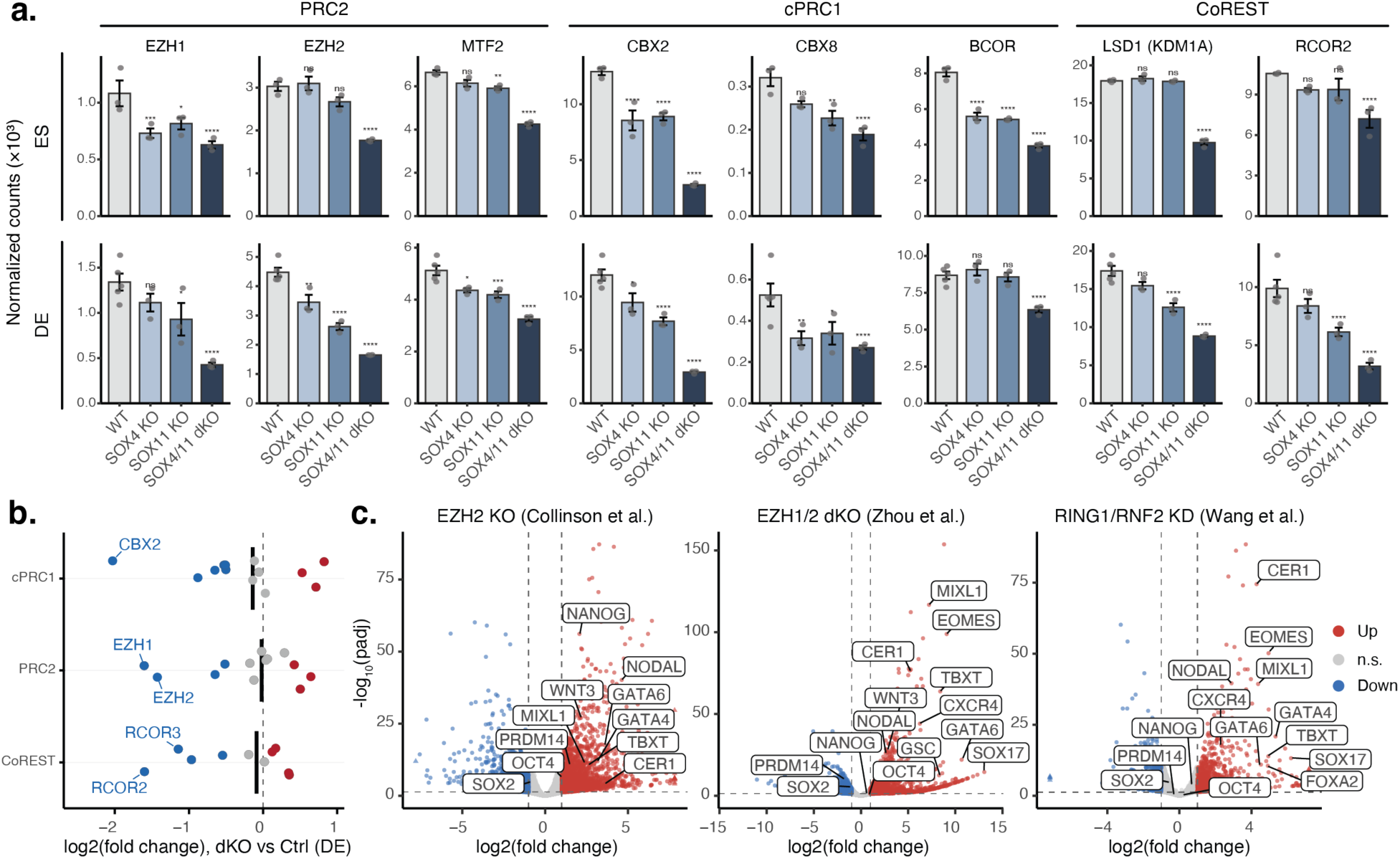
Silencing complex expression in SOX4/11 knockouts, and published Polycomb perturbation analysis. **a)** Normalized expression of representative PRC2, cPRC1, and CoREST complex genes across genotypes in ES and DE cells. Y axis shows DESeq2 size-factor normalized counts (n=3 per genotype); bars represent mean ±SEM. Asterisks show BH-adjusted p-values versus WT (* < 0.05, ** < 0.01, *** < 0.001, **** < 0.0001; ns, not significant). **b)** Differential expression of canonical PRC1, PRC2 and CoREST genes in the DE dKO. **c)** Volcano plots displaying log2(fold changes) and -log10(adjusted p-values) for perturbations to Polycomb components in three published studies. Representative mesendoderm and pluripotency markers are highlighted.

**Figure S6.**
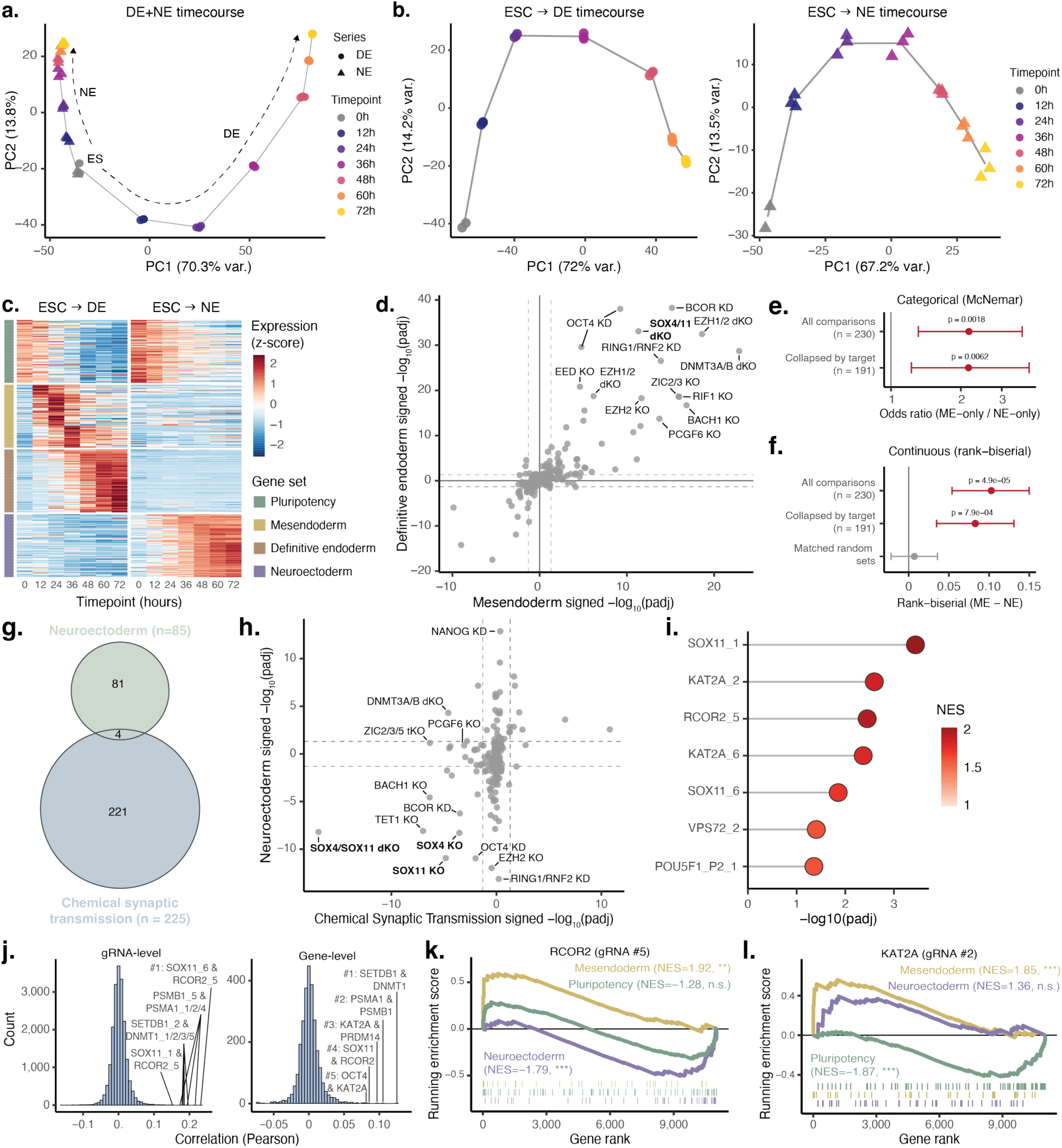
Characterization of developmental gene sets and regulators of lineage gene expression in hPSCs. **a)** PCA of bulk RNA-seq samples across parallel DE and NE differentiation timecourses from a shared ES starting point. Colors indicate timepoints, shapes indicate differentiation lineage. **b)** PCA of DE (left) and NE (right) differentiation time courses, analyzed separately. **c)** Heatmaps displaying normalized expression of genes in the pluripotency, mesendoderm, definitive endoderm, and neuroectoderm gene sets across the DE and NE differentiation timecourses. **d)** Scatter plot comparing signed −log10(adjusted P values) from GSEA of the mesendoderm (x-axis) and definitive endoderm (y-axis) gene sets across 230 published hPSC perturbations and SOX4/SOX11 knockout experiments from this study. Selected perturbations are labeled. **e)** Odds ratios comparing the number of published hPSC perturbations that significantly upregulate only the mesendoderm gene set to the number that significantly upregulate only the neuroectoderm gene set. Estimates are shown across all 230 perturbations and after collapsing perturbations by target gene (n = 191). A gene set was considered upregulated at NES > 1.5 and adjusted P < 0.05. Error bars indicate 95% confidence intervals. P values were calculated using an exact McNemar test. **f)** Differences in rank-biserial correlation between the mesendoderm and neuroectoderm gene sets (ME − NE) across the same perturbations, calculated from shrunken log2 fold changes. Points indicate Hodges–Lehmann estimates, and error bars indicate 95% confidence intervals. P values were calculated using a Wilcoxon signed-rank test. Grey indicates the median and 95% range of estimates from 1,000 pairs of random gene sets, matched to the lineage gene sets on expression and fold-change variance. **g)** Venn diagram displaying overlap of the neuroectoderm gene set from (c) and the Chemical Synaptic Transmission (GO:0007268) Gene Ontology term. **h)** Scatter plot comparing signed −log10(adjusted P values) from GSEA of the chemical synaptic transmission (x-axis) and neuroectoderm (y-axis) gene sets across 230 published hPSC perturbations and SOX4/SOX11 knockout experiments from this study. Selected perturbations are labeled. **i)** Top mesendoderm-upregulating active gRNAs from the ES Perturb-seq screen, ranked by −log10(adjusted P value) from GSEA. Point colors indicate normalized enrichment scores (NES). **j)** Distributions of pairwise Pearson correlations between perturbation profiles in the ES Perturb-seq dataset, calculated at the gRNA level (left) or after averaging gRNA-level profiles by target gene (right). The most highly correlated perturbation pairs are highlighted. **k-l)** GSEA enrichment plots of mesendoderm, neuroectoderm and pluripotency gene sets following knockdown of RCOR2 (gRNA #5) or KAT2A (gRNA #2) in the ES Perturb-seq screen. Normalized enrichment scores and significance are indicated for each gene set.

